# Symbiont-derived OMP activates dormant mitochondria and restores calcium-dependent mitochondrial function

**DOI:** 10.64898/2026.12.14.773802

**Authors:** Shenlu Qin, Lei Wang, Matthew H Sieber

## Abstract

Mitochondrial dysfunction is a defining feature of aging and numerous diseases, yet strategies to restore mitochondrial function remain limited. Here, we identify symbiont-derived proteins as a previously unrecognized class of host-directed effectors that actively enhance mitochondrial performance. We show outer membrane protein (OMP) activates dormant mitochondria and improves oxidative phosphorylation, membrane potential, redox balance, and calcium handling across *Drosophila*, mouse and human cell models. These effects are rapid, robust, and conserved, indicating a fundamental mechanism of action. Mechanistically, OMP associates with host mitochondria and increases mitochondrial calcium levels, enhances coupled respiration, improves respiratory efficiency, and reduce oxidative stress. These effects support a direct improvement in mitochondrial physiology rather than a nonspecific stress response. Unlike approaches that primarily compensate for mitochondrial dysfunction, OMP suppresses oxidative stress while restoring mitochondrial activity. Notably, our findings establish OMP as a symbiont-derived protein capable of restoring key features of mitochondrial physiology. Together, this work uncovers a new paradigm that provides a foundation for developing new mitochondrial tools and therapeutic concepts.

## Introduction

Mitochondria are essential for cellular metabolic health, supporting ATP production, redox balance, biosynthesis, and signaling ^1 2^. During aging, mitochondrial efficiency declines, leading to reduced energy output, elevated oxidative stress, and disrupted homeostasis—factors that contribute to tissue dysfunction and age-related disease ^3,4 5,6^. Mitochondrial impairment is linked not only to normal aging but also to metabolic disorders (e.g., diabetes, obesity), neurodegenerative diseases (e.g., Alzheimer’s, Parkinson’s), cardiovascular disease, and cancer^7 8 9 10^. Despite their central roles in cellular health, mitochondria remain difficult to therapeutically target due to their complex and interconnected functions.

During aging, mitochondria undergo profound changes in calcium signaling, activity, redox balance, metabolism, and overall health that collectively drive functional decline and contribute to age-associated diseases. Calcium uptake by mitochondria becomes blunted, impairing their ability to coordinate energy production with cellular demands and disrupting calcium-dependent enzyme activity in the tricarboxylic acid (TCA) cycle ^11 12 6 5^. At the same time, mitochondrial membrane potential and respiratory efficiency decline, leading to reduced ATP generation and increased production of reactive oxygen species (ROS) ^13 14 15^. This redox imbalance further damages mitochondrial DNA, proteins, and lipids, creating a feedback loop that accelerates dysfunction. Metabolically, aged mitochondria exhibit reduced substrate flexibility, diminished NAD⁺ availability, and impaired coupling between oxidative phosphorylation and redox cycling ^16 2,10^. These changes collectively erode mitochondrial quality control, increase oxidative stress, and alter signaling pathways that regulate inflammation, stem cell maintenance, and tissue repair. As a result, declining mitochondrial health is a central driver of reduced health span and a key mechanistic link to age-associated disorders. Current interventions that aim to restore redox balance offer some benefits but fail to address broader aspects of mitochondrial health ^17–19 20,21^.

Conventional strategies for developing tools and therapies to treat mitochondrial dysfunction rely heavily on large-scale drug screening pipelines—processes that often require extensive personnel, substantial funding, and years of effort to move from compound screening to lead identification. Despite this investment, many candidates fail to target mitochondria and instead exert broad, nonspecific effects on cellular function, limiting their therapeutic utility. Accelerating discovery will require new approaches that are inherently biased toward factors with direct mitochondrial activity, streamlining both basic research and translational development.

To address these limitations, we turned to the highly evolved metabolic interplay between intracellular symbionts and their hosts as a tool for identifying potent, mitochondria-targeting effectors. For an intracellular symbiosis to persist, the symbiont must reprogram host physiology in ways that allow it to obtain the metabolites and biomolecules it needs to replicate without harming or killing the host. In stable symbiotic relationships, the symbiont must also provide a physiological benefit to the host; otherwise, the association is likely to be eliminated by natural selection. Importantly, these metabolic interactions must remain dynamic, adapting to changes in environmental conditions and nutrient availability. Hosts and their intracellular symbionts have evolved highly sophisticated and dynamic metabolic relationships. Through millions of years of natural selection, commensal symbionts have developed powerful strategies to modulate host metabolism without disrupting overall host physiology ^22–26^. In many cases, intracellular symbionts directly interact with and influence host organelles such as mitochondria ^27–31^. Despite extensive co-evolution between intracellular microbes and their hosts, no symbiont-derived factors have been shown to restore host mitochondrial function.

We exploited this relationship and discovered that *Wolbachia*, an intracellular bacterium from the *Rickettsia* family, enhances host mitochondrial activity in *vivo* by preventing the suppression of mitochondrial function during oocyte quiescence. We identified two previously uncharacterized bacterial proteins, outer membrane protein (OMP; A0A098ARK9 / UPI0005129445) and Wolbachia surface protein (WSP; A0A1S6QVT5 / UPI0009C2E23F), that enrich in host mitochondria and enhance membrane potential and respiration without increasing oxidative stress. These findings identify OMP as a symbiont-derived protein capable of restoring key features of host mitochondrial physiology. Remarkably, OMP improves mitochondrial function across species, including human cells, and can restore processes disrupted by mitochondrial dysfunction. These findings highlight host-symbiont interactions as a powerful source of mitochondrial regulators and identify OMP as a promising tool for both basic research and a means to rescue mitochondrial-function-dependent cell behaviors

## Results

To identify novel mitochondrial effectors, we developed a five-step discovery pipeline. We began by selecting a host–symbiont system with known commensal or symbiotic metabolic interactions, prioritizing models that exhibit conserved effects across hosts. Second, we characterized the host metabolic changes induced by the symbiont to determine whether these alterations reflect a beneficial outcome. Third, we employed organelle-specific mass-spec screening to identify symbiont-derived proteins enriched in host mitochondria. Fourth, we tested individual candidate factors for their ability to regulate metabolic function in a conserved manner across *Drosophila*, murine, and human cell models. Finally, we expressed these effectors in models of mitochondrial dysfunction to evaluate their capacity to restore key aspects of mitochondrial health and function. This framework allows systematic identification and functional assessment of evolutionarily conserved effectors that modulate mitochondrial biology across species.

To discover novel mitochondrial effectors for basic research and therapeutic development, we focused on the non-pathogenic intracellular bacterium *Wolbachia* and its interactions with its hosts^32^. Our initial studies centered on the double membrane-bound rickettsial bacterium *Wolbachia* and its host, *Drosophila melanogaster*, for 4 key reasons:

1. *Wolbachia* infects a wide variety of hosts, including nematodes and diverse arthropods, indicating that it targets evolutionarily conserved features of mitochondrial function. ^32^.
2. *Wolbachia* has been shown to enhance stress tolerance and reduce developmental defects in *Drosophila* ^33–36^
3. As a member of the Rickettsia family—the closest known relatives of mitochondria—*Wolbachia* shares key features with mitochondria and likely possesses effective mechanisms to modulate their function. ^37,38^.
4. *Drosophila* oogenesis includes a developmentally programmed suppression of mitochondrial activity, providing a robust *in vivo* system for identifying factors that reactivate mitochondrial function. ^39–41^

Despite suggestions that Wolbachia relies on host metabolites, a critical gap persisted: previous studies were primarily descriptive, lacked cell-type resolution, and had not identified the specific symbiont factors that drive host metabolic reprogramming.

### *Wolbachia* activates dormant mitochondria in quiescent oocytes

We investigated the impact of *Wolbachia* infection on host mitochondrial function using *Drosophila* oocytes as a model (Figure Supplement1 A, B). Although *Wolbachia*-infected ovaries were slightly smaller than controls (Figure Supplement1C, D), they produced a comparable number of eggs. We examined the mitochondrial respiratory rate in stage 14 egg chambers to assess the impact of *Wolbachia* infection on mature *Drosophila* oocytes. We conducted these assays with 2 independent replicates, and each experiment was reproduced 4 times, providing 8 data points per group. Mature *Drosophila* oocytes are typically metabolically quiescent (mitochondrial respiratory quiescence, MRQ) with minimal mitochondrial activity ^39–41^. However, *Wolbachia* infection increased their oxygen consumption rate (OCR) by approximately threefold (Figure 1A) indicating these once dormant mitochondria are now active. Using TMRE staining of mitochondrial membrane potential we assess whether infected ovarioles also exhibited elevated and persistent mitochondrial membrane potential during development. While control ovarioles lose membrane potential in stage 10 of oogenesis, a significant percentage of *Wolbachia*-infected ovarioles maintain consistently high membrane potential in late oogenesis (Figures 1B, C). The effect of *Wolbachia* infection is unique, given most factors that induce respiration uncouple the mitochondria and reduce membrane potential (Figure Supplement1E). We examined mitochondrial and endoplasmic reticulum (ER) localization in control and *Wolbachia*-infected ovarioles using organelle-specific markers (ATP5A and KDEL antibodies). Normally, mitochondria and ER localize to perinuclear regions during oocyte growth but disperse in the cytoplasm upon entry into quiescence (Figure 1D; Figures S1F, G) ^39–41^. In contrast, *Wolbachia* infection prevented this dispersal, with mitochondria (ATP5A) remaining perinuclearly enriched (Figures 1D, E). We did not observe any significant change in total fluorescence in our mitochondrial marker staining. A similar pattern was observed with the ER marker KDEL (Figures S1 G, H), suggesting that *Wolbachia* may coordinately regulate the ER and mitochondria. We examined mitochondrial morphology using electron microscopy and found that *Wolbachia* infection is associated with significant changes in mitochondrial cristae shape(Figure Supplement2F), including the presence of *Wolbachia*-induced vesicles, and the apparent formation of mitochondrial-derived compartments (Figure 1F) ^42^. We also observed *Wolbachia* in close contact with host mitochondria (Figure 1F). Taken together, *Wolbachia* infection affects multiple aspects of mitochondrial biology and restores mitochondrial activity in quiescent eggs that are typically metabolically dormant.

**Figure 1:**
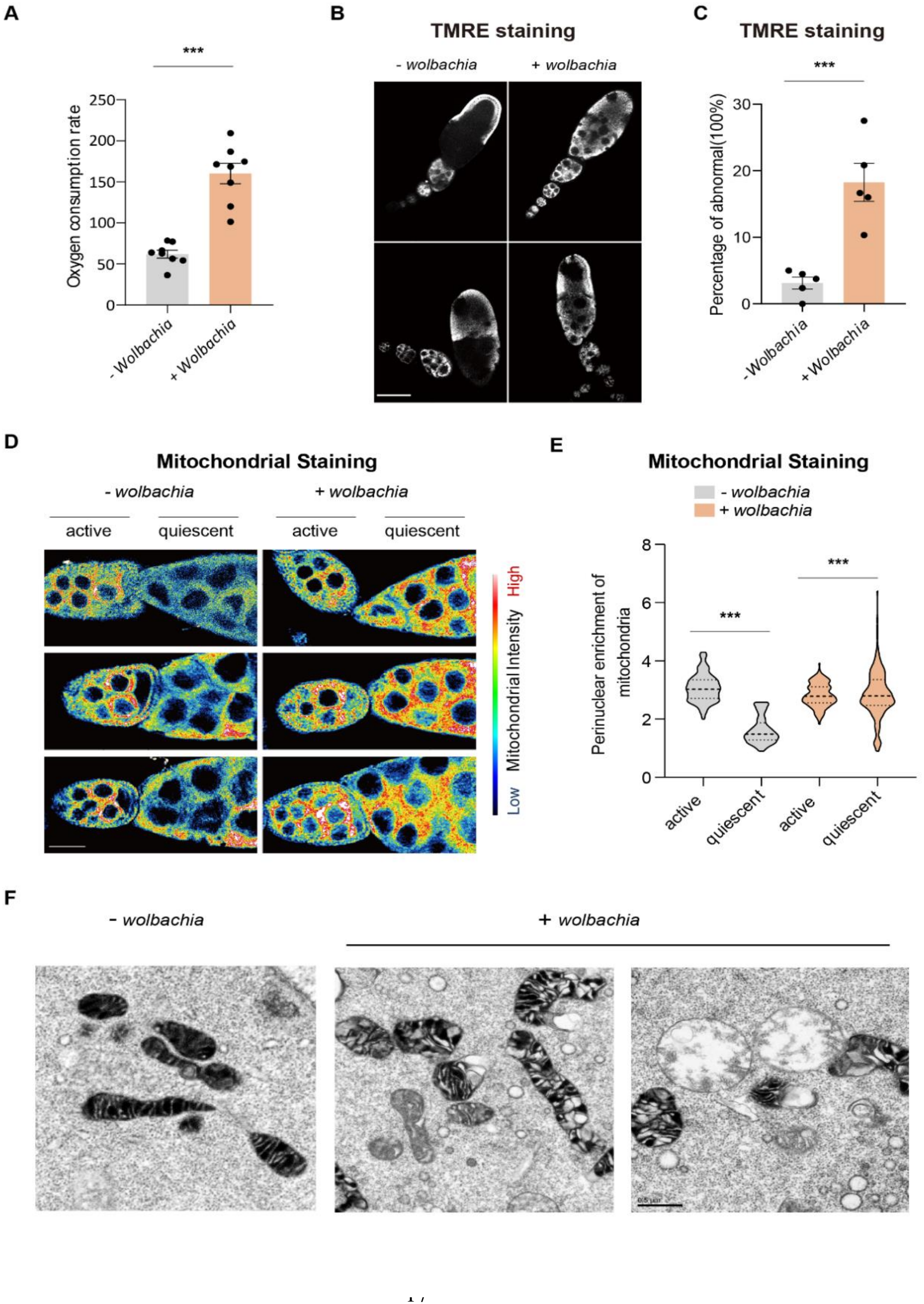
Intracellular symbionts activate host mitochondrial activity. A) Oxygen consumption rate (OCR) measurements of staged egg chambers (5 egg chambers /sample) from control and *Wolbachia*-infected flies. (n=8 independent replicates) B) Representative images of TMRE-stained ovarioles from control and *Wolbachia*-infected flies. Scale bar, 20 μm. C) Quantification of the percentages of abnormal persistent mitochondrial membrane potential based on TMRE staining. (n=4 independent replicates) D) Representative Images of ATP5a staining from control and *Wolbachia*-infected stage 7 (active) and stage 10 (quiescent) egg chambers. Images are shown using a Fire LUT. Scale bar,10 μm. E) Quantification of perinuclear mitochondrial enrichment (ATP5a and DAPI staining) from control and *Wolbachia*-infected stage 7 and stage 10 (quiescent) egg chambers. (n=6 independent replicates, more than 150 nuclei for each group are taken into account) F) Representative EM images of control and *Wolbachia*-infected staged egg chambers. Scale bar, 0.5 μm. (n=4 independent replicates) Data are presented as the mean ± SEM in (A), (C), and the violin box plots in (E). Differences between two groups were analyzed by unpaired t test. For differences among multiple groups, one-way analysis of variance (ANOVA) followed by Tukey’s test was used. Differences between multiple groups with two variations were analyzed by two-way ANOVA. \*\*\**p* < 0.001.

### *Wolbachia* reprograms host oxidative metabolism to promote its propagation

Given that we observed profound changes in mitochondrial respiration in response to *Wolbachia* infection, we assessed the impact of *Wolbachia* infection on the small molecule composition of mature egg chambers. We employed LC/MS metabolomics to investigate how *Wolbachia* infection affects host metabolism. Ten biological replicates of stage 14 oocytes were collected from control and *Wolbachia*-infected females and analyzed using a previously established LC/MS pipeline. After samples were processed, our raw spectra data were imported and analyzed using MetaboAnalyst 6.0. All metabolites discussed have a VIP value greater than 1 (Figures S2 A, B). Among several altered pathways, the most significantly affected were purine biosynthesis, cysteine and methionine metabolism, and nicotinamide metabolism (Figure 2A; Figure Supplement2C). Specifically, we observed decreased levels of S-adenosylmethionine, along with increases in methionine, cystathionine, and cysteine (Figures 2B, D; Supplemental Table 1), indicating disruption of the methionine cycle. In contrast, nicotinamide adenine dinucleotide (NAD) biosynthesis intermediates, nicotinamide and Nicotinamide mononucleotide(NMN), were elevated significantly in the presence of *Wolbachia* infection (Figure 2C), suggesting enhanced NAD production to support *Wolbachia* propagation. Additionally, infected cells exhibited an accumulation of long-chain acyl-carnitines (C14–C16) and depletion of short-chain forms (C4–C8), consistent with a reprogramming of redox metabolism (Figure S2D).

**Figure 2:**
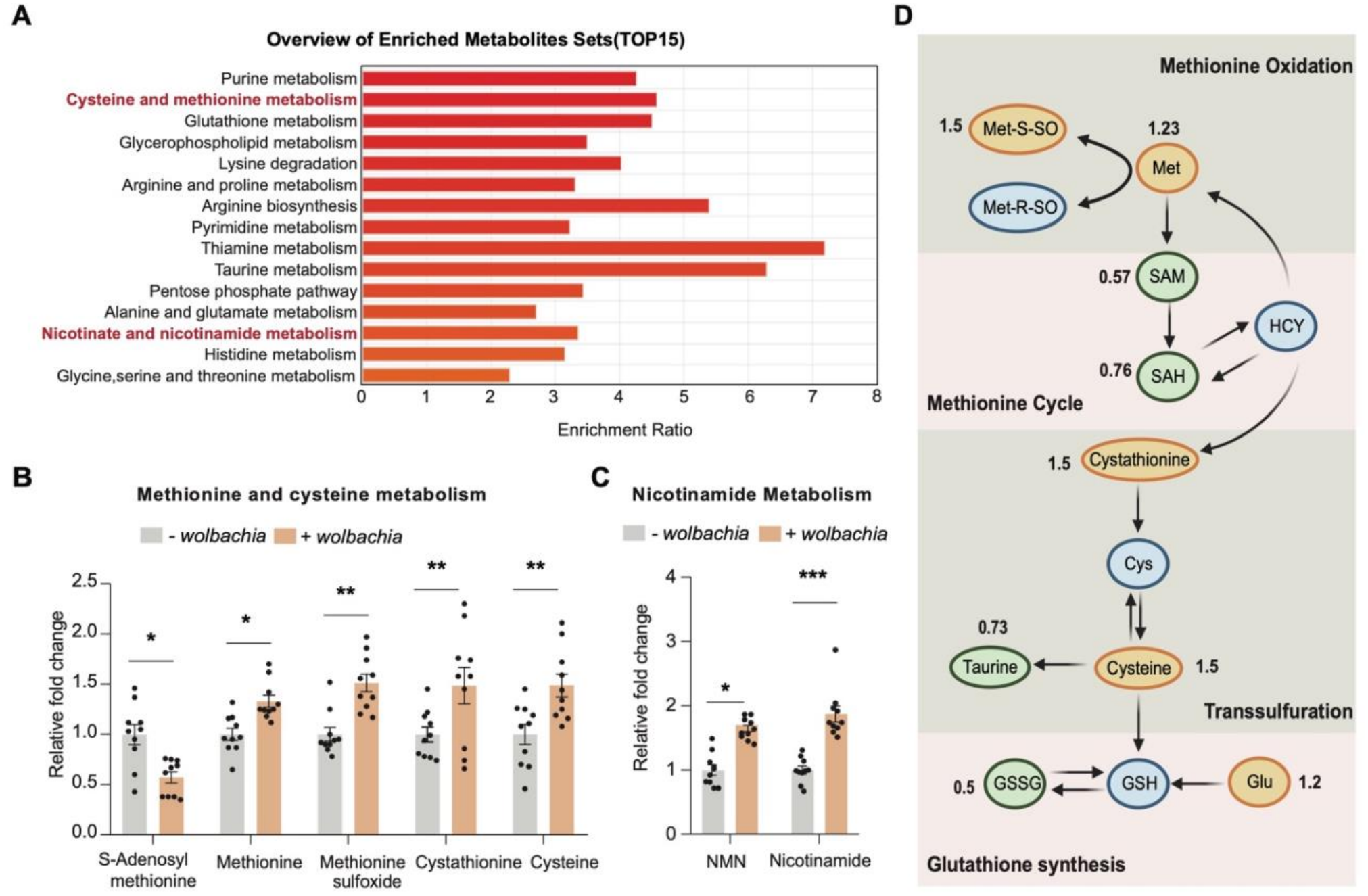
Bacterial intracellular symbionts regulate mitochondria to reprogram the host’s redox balance. A) Pathways enrichment analysis (Metaboanalyst 6.0) of LC/MS data comparing stage 14 egg chambers from control and *Wolbachia*-infected flies. (n=10 independent samples) B) Levels of methionine cycle intermediate from control and *Wolbachia*-infected egg chambers. (n=10 independent samples) C) Levels of nicotinamide and nicotinamide mononucleotide (NMN) from control and *Wolbachia*-infected egg chambers. (n=10 independent samples) D) A model depicting the changes of metabolites from control and *Wolbachia*-infected egg chambers involved in methionine and cysteine metabolism. Listed numbers indicate the fold change of indicated metabolites (*Wolbachia*-infected vs ctrl). Data are presented as the mean ± SEM in (B, C). All metabolites shown in this figure had a VIP score >1. We also include p-values calculated by students T-test for clarity in Supplemental Table 1. Differences between two groups were analyzed by unpaired t test. For differences among multiple groups, one-way analysis of variance (ANOVA) followed by Tukey’s test was used. Differences between multiple groups with two variations were analyzed by two-way ANOVA. ns, not significant, \**p* < 0.05, \*\**p* < 0.01, \*\*\**p* < 0.001.

To assess whether increased mitochondrial activity promotes *Wolbachia* growth, we prevented MRQ by silencing GSK3 via RNAi^39–41^. Our previous work has shown that GSK3 functions late oogenesis to shut down mitochondrial function in quiescent stage 14 egg chambers^39–41^. Silencing GSK3 in the fly germline led to elevated mitochondrial activity and increased *Wolbachia* abundance in stage 14 egg chambers (Figure 3 A, B). These data suggest that Wolbachia require active mitochondria in mature oocytes to drive Wolbachia propagation. We tested the roles of NAD and cysteine metabolism by silencing key biosynthetic enzymes. Using MTD-GAL4 to express UAS-RNAi transgene in the germline, we inhibited NAD and methionine/cysteine metabolism in developing egg chambers. We then crossed these MTD/UAS-RNAi female flies to Oregon R males to assess the impact of silencing these enzymes in the germline had on whole animal *Wolbachia* levels in the progeny (Figure Supplement3A). Knockdown of the NAD synthesis enzyme NAPRT significantly reduced *Wolbachia* levels in oocytes (Figure 3C), with effects persisting into the next generation (Figures S3 A-C). NAPRT is a key enzyme that promotes NAD biosynthesis via the Preiss-Handler pathway. *Drosophila* lack QAPRT and thus cannot synthesize NAD by the tryptophan/Kynurenine pathway; they rely on the Preiss-Handler pathway and the salvage pathway to maintain NAD levels. Conversely, suppressing cysteine metabolism by silencing methionine cycle enzymes (CTH, SAMS, PCYT, GNMT) enhanced *Wolbachia* levels in oocytes (Figure 3C). These changes in germline *Wolbachia* number in the maternal germline dictated the same changes in Wolbachia burden in the next generation (Figures S3 B, C). Disrupting NAD biosynthesis in the germline eliminated *Wolbachia* in progeny, whereas inhibiting cysteine metabolism led to corresponding increases in whole animal *Wolbachia* levels in progeny. These RNAi knockdown results were further confirmed by dietary supplementation of individual metabolites. We evaluated the effects on *Wolbachia* level of infected flies by supplementing their diet with metabolites involved in cysteine biosynthesis, specifically methionine (Met) or N-acetylcysteine (NAC). We found that NAC or Methionine supplementation reduced *Wolbachia* levels significantly (Figure 3D) in *Drosophila* ovaries. Interestingly, treatment of Wolbachia infected flies with NAC in one one generation lowers host mitochondrial function to normal levels similar tetracycline treatment suggesting NAC can be used to treat host Wolbachia infection acutely(Figure Supplement2E). Together, these data suggest that blocking NAD synthesis or boosting cysteine availability effectively suppresses *Wolbachia* propagation.

**Figure 3:**
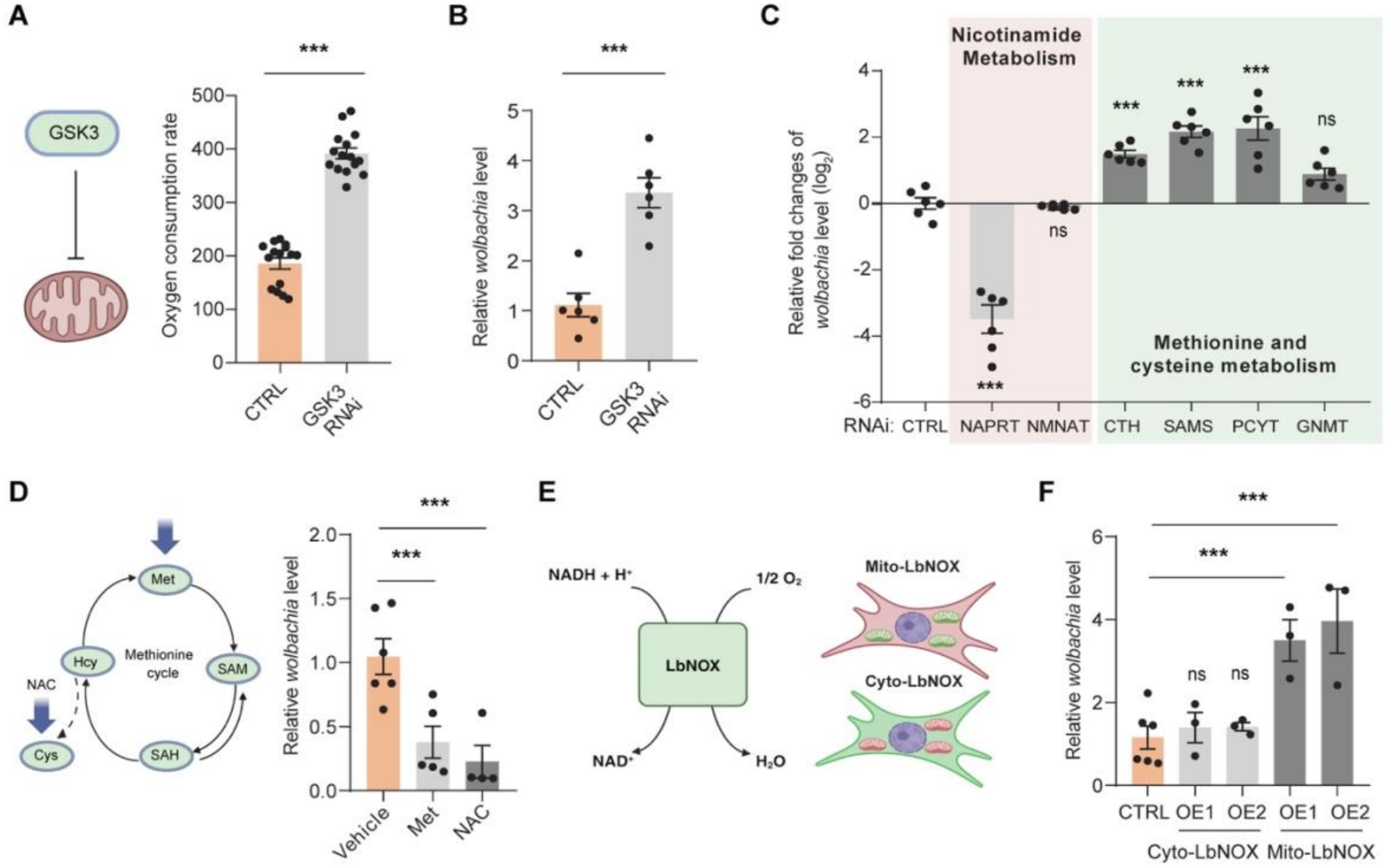
***Wolbachia* tunes host mitochondrial NAD+ and cysteine metabolism to promote propagation.** A) OCR measurements from control and GSK3-RNAi egg chambers. (n=4 independent samples) B) *Wolbachia* DNA levels from control and GSK3-RNAi egg chambers. (n=6 independent replicates). C) *Wolbachia* DNA levels from ovaries where the listed gene has been silenced in the germline. (n=6 independent replicates). D) *Wolbachia* DNA levels from the oocytes of *Wolbachia*-infected flies fed with either vehicle or cysteine precursors (Met, 20 mM, NAC, 10 mM). Met stands for methionine, NAC stands for N-acetylcysteine. (n=6 independent replicates). E) A model depicting the cyto-LbNOX and mito-LbNOX system we used in our *Drosophila* experiments. F) *Wolbachia* DNA levels from ovaries of *Wolbachia*-infected flies with indicated Lb-NOX expression. Two independent insertions were used to control potential background effects in our cyto-LbNOX and mito-LbNOX over expression experiments. (n=3 independent replicates). Data are presented as the mean ± SEM in (A-D, F). All metabolites shown in this figure had a VIP score >1. We also include *p*-values calculated by students T-test for clarity in Supplemental Table 1. Differences between two groups were analyzed by unpaired t test. For differences among multiple groups, one-way analysis of variance (ANOVA) followed by Tukey’s test was used. Differences between multiple groups with two variations were analyzed by two-way ANOVA. ns, not significant, \*\*\**p* < 0.001.

Both NAD and cysteine play major roles in redox balance. To assess whether the redox state in the cytosol or mitochondria influences *Wolbachia* growth, we expressed either cytosolic (cyto-LbNOX) or mitochondrial (mito-LbNOX) forms of LbNOX in *Wolbachia*-infected flies to enhance NAD⁺ regeneration. LbNOX is a bacterial enzyme that converts NADH into NAD+, thereby increasing the NAD/NADH ratio and preventing oxidative stress. We crossed infected MTD-GAL4 females to either UAS-mitoLbNox or UAS-cytoLbNox males and quantified *Wolbachia* DNA levels relative to nuclear DNA amount in ovaries using Q-PCR. Interestingly, Mitochondrial, but not cytosolic, LbNOX expression increased *Wolbachia* levels (Figures 3 E, F), indicating that mitochondrial redox balance is a key factor in supporting *Wolbachia* propagation. We examined the impact of ROS on *Wolbachia* levels by inducing ROS by the expressing a D-amino acid oxidase (DAAO) transgene in the fly germline and feeding the flies food supplemented with non-proteinogenic D-alanine. DAAO is a bacterial enzyme that consumes D-amino acids and produces ROS. While we observed changes in host GSH/GSSG ratios (Figure Supplement3D), we found that inducing ROS production with a DAAO transgene had no effect on *Wolbachia* propagation in the host (Figure Supplement3E). This suggests that oxidative damage and stress are not the primary factors dictating *Wolbachia* propagation in Drosophila. These data also show that the levels of redox metabolites are central to *Wolbachia* propagation.

Our findings demonstrate that *Wolbachia* reprograms host redox metabolism to promote its survival and replication. Notably, *Wolbachia* infection enhances host mitochondrial function by improving respiration, membrane potential, and redox balance, thereby creating a redox environment that benefits both the host and the symbiont. Moreover, all these *Wolbachia*-induced characteristics typically decline in mitochondria-associated conditions, including aging, indicating that *Wolbachia–Drosophila* metabolic interplay represents a valuable model for identifying factors that restore or enhance mitochondrial function in disease models and aging contexts.

### The symbiont proteins, OMP and WSP, enrich in host mitochondrial fractions

To identify novel factors that are produced by the symbiont that enrich in host mitochondria, we developed a procedure to isolate host mitochondria, away from *Wolbachia* at high purity. We began by applying our standard laboratory protocol to isolate mitochondrial fractions from *Wolbachia*-infected *Drosophila*. Using these fractions, we conducted serial refined sucrose gradients to purify mitochondria away from *Wolbachia* contamination (Figure 4A). Purity was validated by PCR, which confirmed the presence of mitochondrial DNA and the absence of *Wolbachia* DNA (Figures S4 A). Our initial analysis focused on symbiont-derived proteins using our established proteomics workflow. Mitochondrial proteins were extracted from five independent biological samples, digested with trypsin and/or chymotrypsin, and analyzed with the assistance from the UTSW proteomics core facility. Spectral data were mapped to the *Wolbachia* proteome, revealing 60 symbiont-derived proteins detected within the mitochondrial fraction. Of these, 10 were above our detection cut-off of 3 peptides. (Figure 4B)(Figure S4C).

**Figure 4:**
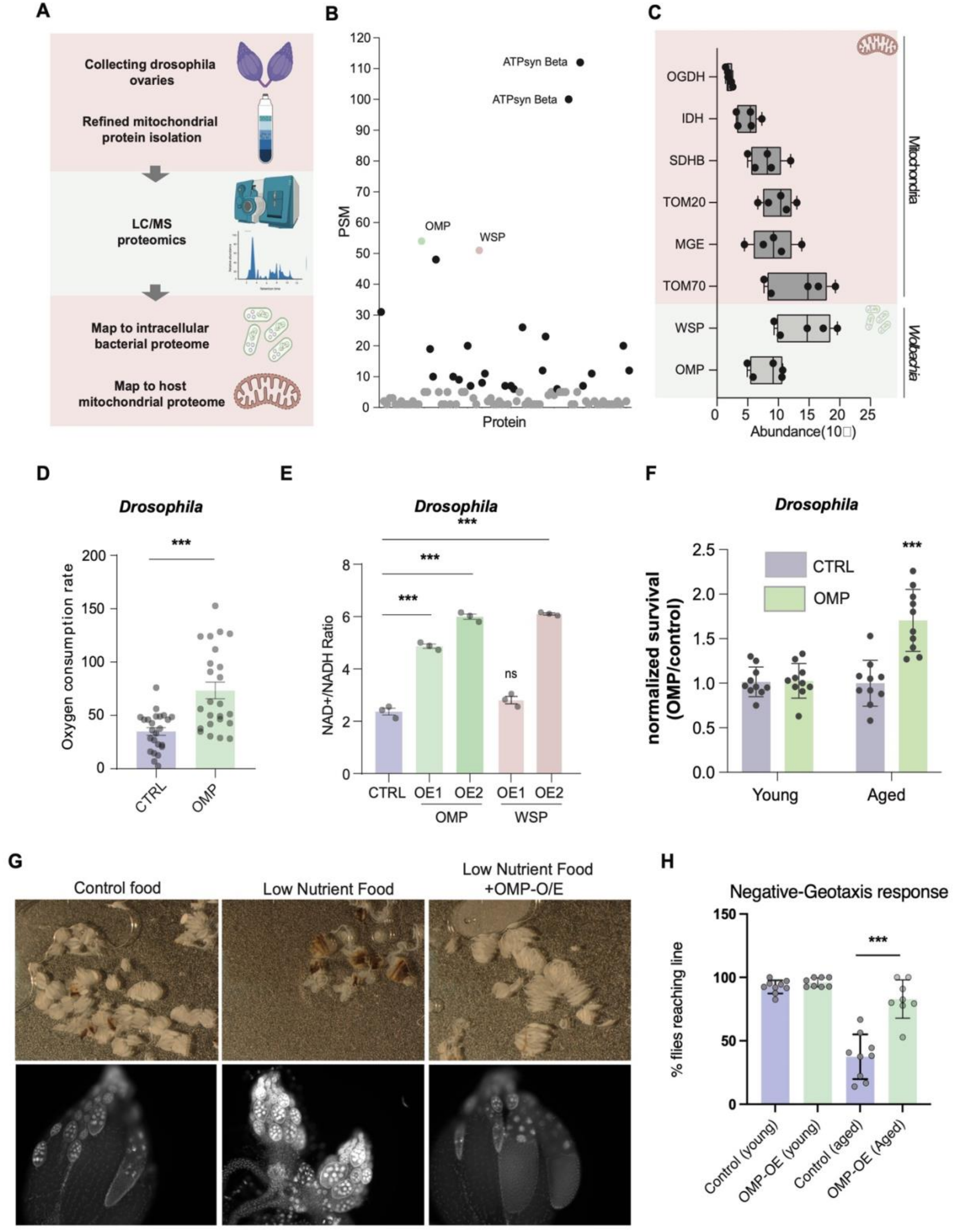
Symbiont-derived proteins enrich in host mitochondria and enhance mitochondrial activity. A) A model depicting our strategy for the ultra-pure isolation mitochondria. A serial gradient approach was employed to ensure there was no *Wolbachia* contamination. (n=5 independent replicates) B) A graph depicting the PSM number of all *Wolbachia* proteins detected in our mitochondrial proteomics data set from *Wolbachia*-infected ovaries. C) Abundance levels of OMP(A0A098ARK9 / UPI0005129445) and WSP(A0A1S6QVT5 / UPI0009C2E23F) in purified mitochondria compared to well-known host mitochondrial proteins. (n=5 independent replicates) D) OCR measurements of *Drosophila* stage 14 egg chambers overexpressing OMP in the germline. (n=12 independent replicates) E) NAD+/NADH ratio in the *Drosophila* female germline that express OMP. 2 independent insertions are shown. (n=3 independent replicates) F) Progeny survival to adulthood from young (1 week) or old (5 week) females. G) Low magnification and DAPI stained images of control ovaries, low nutrient fed ovaries, and low nutrient fed ovaries expressing OMP in the germline. H) Negative geotaxis assays for young and aged flies. Each sample contains 25 flies and each data point is the percentage of flies that crawl up the wall and cross a line 2 inches from the bottom. Data are presented as the mean ± SEM (D-F and H), while box plots with whiskers in (C). Differences between two groups were analyzed by unpaired t test. For differences among multiple groups, one-way analysis of variance (ANOVA) followed by Tukey’s test was used. Differences between multiple groups with two variations were analyzed by two-way ANOVA. ns, not significant, \**p* < 0.05, \*\**p* < 0.01, \*\*\**p* < 0.001.

Two bacterial proteins, OMP (Outer Membrane Protein) (accession# A0A098ARK9 / UPI0005129445) and WSP (*Wolbachia* Surface Protein)(accession# A0A1S6QVT5 / UPI0009C2E23F), were particularly enriched (Figures 4B, C). This result was validated by mitochondrial-IP purification and OMP protein detection by LC/MS(Figure Supplement4D). We found these proteins to be at very high levels in purified mitochondrial fractions. Their abundance was comparable to that of major host mitochondrial membrane proteins, including TOM70, TOM22 (MGE), and SDH, and exceeded that of TCA cycle enzymes such as IDH and OGDH (Figure 4C), suggesting that OMP and WSP accumulate at high levels in the mitochondria.

OMP and WSP are uncharacterized proteins that contain porin-like channels, which have been implicated in the transport of hydrophilic molecules such as calcium and metabolites (Figure Supplement4E) ^43–45 46–49^. Similar bacterial outer channels, such as OMPA, *PorB, PhoE, OMP85,and OMPC* have been shown to efficiently insert and localize to host mitochondrial outer membrane in yeast and mammalian cell models ^50–52^. However, their role in mitochondrial function remains unclear and they have never been characterized as a factor in a symbiotic metabolic relationship. OMP and WSP are putative outer membrane porin-domain-containing channels that do not have significant homology to proteins in higher eukaryotes. In mammals, the mitochondrial outer membrane contains three porin domain-containing proteins (VDAC1–3), suggesting an evolutionary link between bacterial and mitochondrial membrane proteins. These findings reflect the bacterial origin of mitochondria and the evolutionary transition of bacterial outer membrane proteins into mitochondrial counterparts. OMP and WSP both encode porin domain containing membrane channels. However, AlphaFold predictions show that they have domains that extend beyond the channel, suggesting they could be gated or have different selectivity than eukaryotic Porins (Figure Supplement4E). The evolutionary origin of these proteins and their predicted role in the transport of calcium and metabolites in and out of the mitochondria make them excellent candidates for tools to improve mitochondrial function and activity.

### Symbiont proteins activate respiration, and rescue phenotypes associated with mitochondrial dysfunction

We generated transgenic *Drosophila* lines expressing UAS-OMP and UAS-WSP in the germline. While WSP expression had minimal impact on mitochondrial respiration (Figure Supplement5A), OMP expression led to a two-fold increase in oxygen consumption (Figure 4D). These effects are specific to OMP because overexpression of the Drosophila porin domain containing protein VDAC/Porin has no effect on mitochondrial respiration (Figure Supplement5C). Both OMP and WSP increased mitochondrial membrane potential, indicating that they do not uncouple mitochondria (Figure Supplement5B). Additionally, OMP expression increased the NAD⁺/NADH ratio 2-3 fold (Figure 4E), which reduces oxidative stress. The effects of WSP expression on host NAD⁺/NADH ratios were inconsistent between transgenes(Figure 4E). (NAD/NADH levels were measured in ovarian lysates using a commercial kit). Because malate–aspartate shuttle activity is influenced by mitochondrial membrane potential and facilitates cytosolic NAD⁺ regeneration, the OMP-induced increase in membrane potential may enhance MAS activity and contribute to the elevated NAD⁺/NADH ratio. ^53 54,55^. As a result, OMP expression could improve aging associated disorders by improving mitochondrial function and redox state. Defective mitochondrial function and oxidative stress are key drivers of many age-associated phenotypes. In *Drosophila*, maternal aging leads to an approximately threefold reduction in offspring survival by four weeks, driven primarily by elevated embryonic and pupal lethality ^56^. This decline in reproductive fitness is highly conserved in systems ranging from invertebrates to humans. We found that while OMP expression has no effect on the survival of progeny of young (1 week) mothers, OMP expression in germ cells of aged females(5-week-old) significantly improved progeny survival by approximately 70%(Figure 4F). Taken together, these data show that OMP expression activates dormant mitochondria and improves redox state enough to restore oocyte quality and prevent the age associated physiological decline in fitness. Using negative geotaxis assays, we assessed age-related changes in Drosophila neuromuscular function by measuring the climbing response following a vial tap. Consistent with previous studies, neuromuscular function declined with age, with approximately 60% of aged flies failing to exhibit a geotaxis response. In contrast, OMP overexpression in neurons (with syn-GAL4) preserved neuromuscular function in aged flies, resulting in a significantly improved climbing response compared to GFP expressing controls (Figure 4H). This suggests that OMP mediated improvement of mitochondrial function in ages flies prevents the decline in neuromuscular function seen in aged flies. Taken together these data suggest OMP expression can restore tissue function during aging.

Mitochondria are pivotal for oocyte quality, developmental competence, and linking metabolic status to tissue development. Previous studies show that starvation arrests oocyte development, leading to markedly smaller ovaries^57^. Our prior work linked this starvation-induced arrest to reduced mitochondrial membrane potential and respiration ^41 40^(Fig S5E). However, it remained unclear if mitochondrial dysfunction caused the arrest or was merely a consequence. Leveraging OMP’s ability to boost mitochondrial activity, we fed control and germline-OMP-expressing flies either standard or nutrient-deficient food (20% caloric value) for three days. While control females on the deficient diet experienced complete oocyte developmental arrest and small ovaries, OMP expression prevented this arrest and restored ovary size(Figure 4 G)(Figure Supplement5D). This suggests that reduced mitochondrial function is a major causal factor in starvation-induced oogenesis arrest and highlights OMP as a tool to investigate mitochondrial dysfunction’s role in development and disease.

### OMP improves mitochondrial function across species

To test whether OMP and WSP enhance mitochondrial function across species, we expressed them in NIH3T3 cells. NIH3T3 cells are a non-cancerous cell line with normal mitochondrial function. This model allows us to effectively examine specific aspects of mitochondrial function, such as mitochondrial coupling, ATP production, proton leakage, and reserve respiratory capacity. Both proteins significantly increased mitochondrial respiration (Figure 5A), ATP production, and respiratory capacity (Figure 5B) in mouse NIH3T3 cells. Consistent with our *Drosophila* data, OMP and WSP also elevated mitochondrial membrane potential, indicating that their effects are not due to uncoupling (Figure 5C). In fact, their expression improved mitochondrial coupling efficiency (Figure 5D). Remarkably, we found that OMP expression decreases endogenous ROS levels in our mammalian cell models using Mitosox staining (Figure 5E). Moreover, OMP expression significantly reduced the high ROS levels caused by treating cells with the mitochondrial poison Antimycin A (A.A). Typically, factors that increase mitochondrial respiration also increase ROS production, maintaining the same ratio of oxygen consumption to ROS generation. As a result, mitochondrial health and efficiency do not improve. To quantitatively assess mitochondrial health and respiratory efficiency we examined the rate of oxygen consumption relative to ROS produced by calculating an ratio. A higher OCR/ROS ratio indicates improved ATP-producing respiration, improved coupling, and reduced oxidative stress. Interestingly, by both increasing OCR and decreasing ROS OMP expression effectively improves mitochondrial health and allows the mitochondria to consume 7 times more oxygen relative to the amount of ROS produced compared to vector controls (Fig. 5F) indicating that OMP is a promising candidate for treating mitochondrial dysfunction in disease models. While increased mitochondrial activity often leads to oxidative stress due to uncoupling and ROS generation, OMP and WSP enhance mitochondrial function by maintaining membrane potential, increasing coupling, and reducing endogenous ROS production. This suggests that OMP likely enhances mitochondrial respiration and increases MAS activity and NAD⁺ regeneration, which may explain the higher NAD⁺/NADH ratio and reduced oxidative stress we observe ^53^. Although stressors such as inflammation can increase mitochondrial respiration, this increase often reflects pathological uncoupling that promotes ROS production, oxidative stress, heat generation, and loss of membrane potential ^58–61 6^. By contrast, OMP improves mitochondrial function by enhancing coupled respiration, stabilizing membrane potential, and reducing ROS and oxidative stress. Together, these findings demonstrate that OMP and WSP can improve mitochondrial health by enhancing mitochondrial efficiency and reducing oxidative stress across various species.

**Figure 5:**
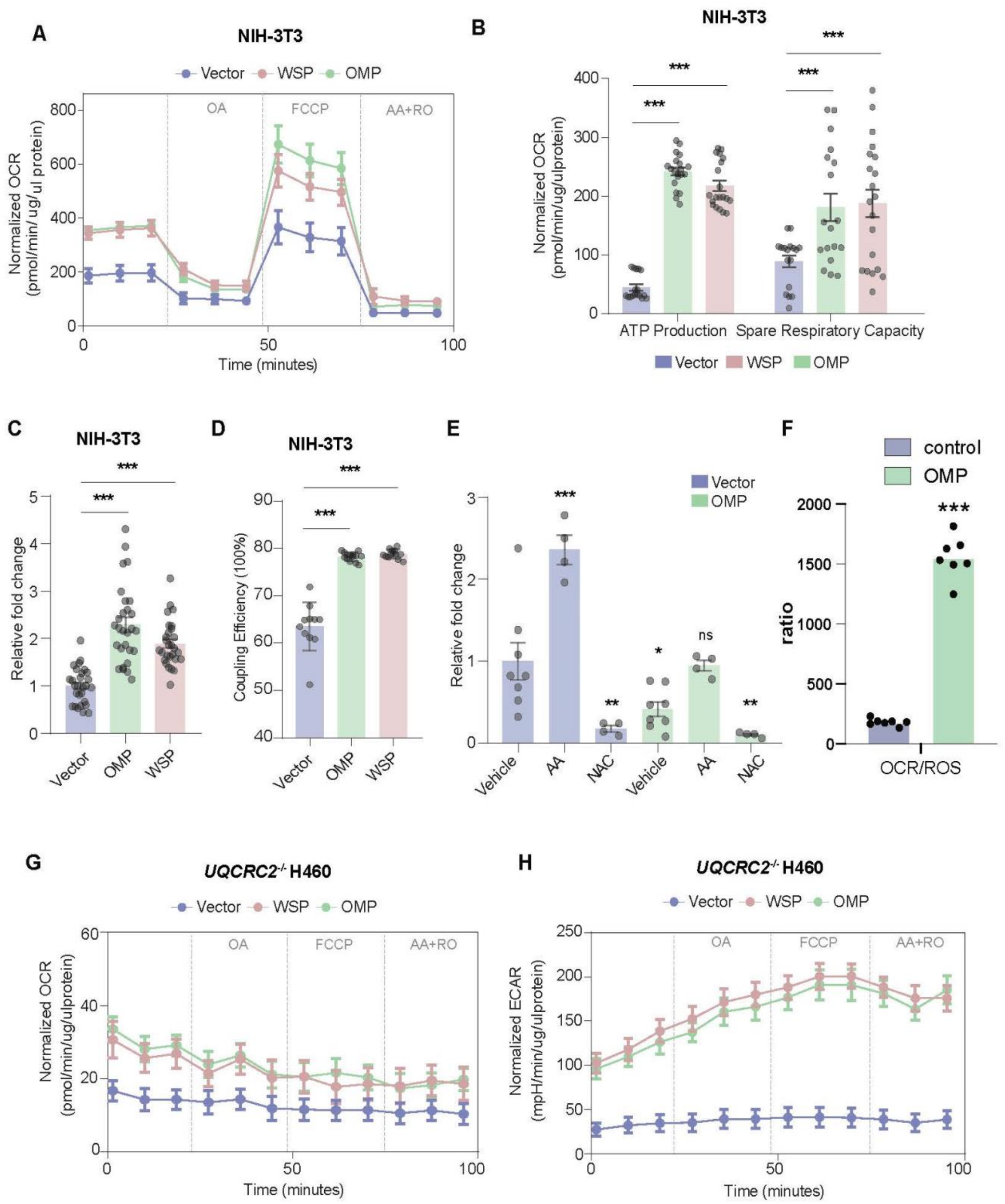
OMP and WSP expression improve mitochondrial function across species. A) OCR measurements of NIH-3T3 cells that express either Vector, OMP or WSP. (n=15 independent replicates) B) Measurements of ATP production and respiratory capacity from NIH-3T3 cells that express either Vector, WSP or OMP. (n=15 independent replicates) C) Mitochondrial membrane potential measurements (JC10) of NIH-3T3 cells expressing either Vector, WSP or OMP. (n=6 independent replicates) D) Mitochondrial coupling efficiency measurements from NIH-3T3 cell expressing either Vector, WSP or OMP. (n=15 independent replicates) E) Plate reader-based assays of ROS levels using MitoSOX-green ROS indicator for vectors controls and OMP expressing cells. (n=8). F) Measurements of basal oxygen consumed relative ROS produced in control and OMP expressing cells. Expressed as a ratio OCR/ROS. G) OCR measurements of *UQCRC2* mutated H460 cells that overexpress either Vector, WSP or OMP. (n=10 independent replicates) H) Extracellular acidification rate (ECAR) measurements of *UQCRC2* mutated H460 cells that overexpress either Vector, WSP or OMP. (n=10 independent replicates) Data are presented as the mean ± SEM. Differences between two groups were analyzed by unpaired t test. For differences among multiple groups, one-way analysis of variance (ANOVA) followed by Tukey’s test was used. Differences between multiple groups with two variations were analyzed by two-way ANOVA. ns, not significant, \**p* < 0.05, \*\**p* < 0.01, \*\*\**p* < 0.001.

### OMP restores mitochondrial health in mammalian models of mitochondrial dysfunction

For a tool to provide a physiological benefit, it must restore healthy mitochondrial function, not just increase respiration. Based on the results that OMP enhances mitochondrial activity while preventing ROS production, we further tested their ability to improve function in a human cell model of mitochondrial dysfunction. We used H460 human cells with a null mutation in *UQCRC2*, a complex III subunit, which renders them unable to respire (a gift from the DeBerardinis lab) ^62 63^. These cells also show low levels of glycolysis, likely due to defective NAD⁺ regeneration by the mitochondria ^54,55^.

As expected, expressing OMP or WSP did not restore mitochondrial respiration (Figure 5G) because these cells lack a functional complex III. However, both significantly enhanced compensatory glycolysis, increasing ECAR by 4–5 fold (Figure 5H), consistent with increased membrane potential and NAD⁺ production. This increase in glycolytic activity may reflect improved mitochondrial redox exchange, potentially through membrane-potential-dependent malate–aspartate shuttle activity and enhanced cytosolic NAD⁺ regeneration. ^54,55^. Additionally, *UQCRC2* mutant cells display a more elongated shape than wild-type H460 cells, and OMP expression corrected the morphological defect in these cells, reducing their abnormal elongation (Figure Supplement6). Together, these findings demonstrate that OMP and WSP provide physiological benefits that extend beyond boosting respiration, including the restoration of key metabolic functions in disease models.

Although increasing mitochondrial respiration can be beneficial, stimulating dysfunctional mitochondria may worsen the disease. Therefore, we aimed to determine whether OMP enhances healthy mitochondrial function and whether its expression can rescue phenotypes caused by mitochondrial dysfunction. We extended our analysis of OMP and WSP to a recently developed mouse kidney cancer metastasis model, where the metastatic potential is linked to complex I activity [52]. In this model, Met^High^ cells exhibit normal mitochondrial function and metastasize efficiently, whereas Met^Low^ cells display defective complex I activity, reduced mitochondrial function, and impaired metastatic capacity [52]. Notably, expression of OMP or WSP in Met^Low^ cells significantly improved mitochondrial respiration (Figure 6A), increasing both basal and maximal oxygen consumption, ATP production, and respiratory capacity (Figures S7 A-D). OMP expression also raised ECAR levels in Met^Low^ cells (Figure 6B).

**Figure 6:**
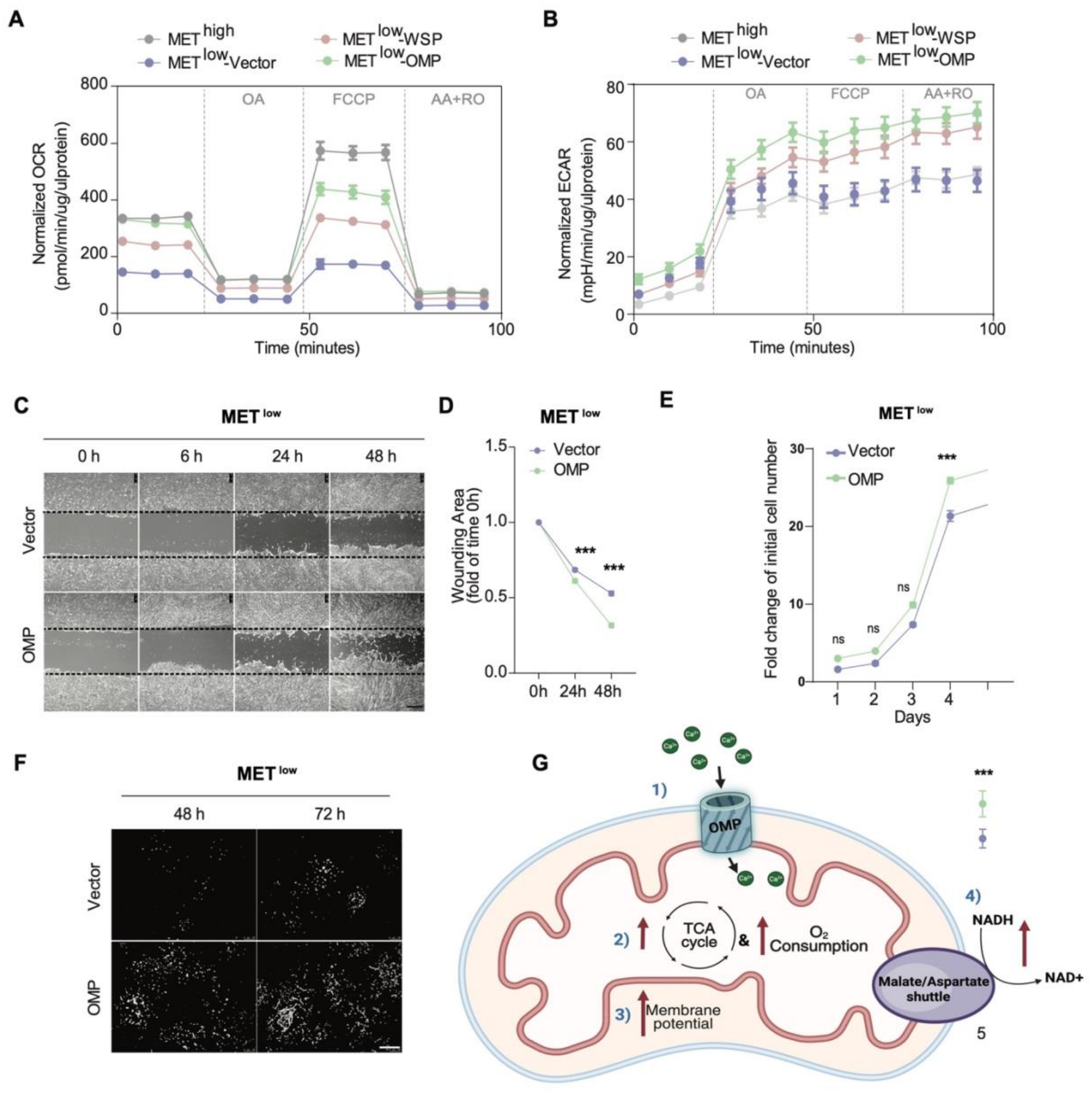
OMP improves mitochondrial health and restores cell behavior in models of mitochondrial dysfunction. A) OCR measurements of 11055 Met^low^, Met High cells and cells that express either Vector, WSP or OMP. (n=15 independent replicates) B) ECAR measurements of 11055 Met^low^ cells expressing either vector OMP or WSP. (n=15) C) Representative bright field photos of scratch cell migration assays at indicated time point for Met^low^ cells that overexpress OMP or not. Scale bar, 500 μm (n=6 independent replicates) D) Quantification of wound area from scratch cell migration assays for Met^low^ and Met^low^ cells that overexpress OMP. E) Measurements of cell growth of 11055 Met^low^ cells that express OMP or not at indicated time. (n=12) F) Representative bright field photos of trans-well cell migration assays at indicated time point for Met^low^ cells that overexpress OMP or not. Scale bar, 500 μm. (n=6 independent replicates) G) Hypothesis for OMP effects on respiration. OMP expression is associated with increased mitochondrial calcium accumulation and enhanced respiratory activity. Pharmacological inhibition supports a requirement for intracellular calcium availability and implicates mitochondrial calcium uptake in the response. Increased mitochondrial calcium is a known inducer of TCA-cycle enzymes, thereby enhancing respiratory substrate supply, membrane potential, and oxidative phosphorylation. Improved mitochondrial membrane potential may also support malate–aspartate shuttle activity and cytosolic NAD⁺ regeneration, contributing to the observed improvements in redox balance. Data are presented as the mean ± SEM. ns, not significant. Differences between two groups were analyzed by unpaired t test. For differences among multiple groups, one-way analysis of variance (ANOVA) followed by Tukey’s test was used. Differences between multiple groups with two variations were analyzed by two-way ANOVA. ns, not significant, \*\*\**p* < 0.001.

To determine whether these mitochondrial improvements translate into functional cellular changes, we assessed cell migration. Cell migration is commonly assayed in mammalian cell models using scratch assays and trans-well assays. Scratch assays involve creating a “scratch” or “wound” in a confluent cell monolayer, then measuring how quickly the cells migrate to cover the empty space. The rate of wound closure indicates the cells’ migratory capacity. Met^Low^ cells exhibit limited motility in scratch; however, OMP expression significantly enhances their migration and increases their rate of division (Figures 6 C-E)^64^. We verified this using an independent trans-well assay. Trans-well assays work by placing cells on a porous membrane suspended over a lower well and assaying the ability of the cells to migrate through the membrane into the lower well in response to an attractant. Consistent with these results we find OMP expression efficiently restores migration in Met^Low^ cells (Figure 6F). These data indicate the OMP-mediated restoration of mitochondrial function can rescue defects in cellular behavior caused by defined disruptions in oxidative metabolism. Although WSP also enhances mitochondrial function, its effects were less consistent in our *Drosophila* assays (Figures 4D, E, S5A). Therefore, we focused our subsequent mechanistic studies on OMP.

To provide insight into the mechanism of OMP in these cells, we considered that both bacterial porins and mammalian VDACs are known to facilitate calcium influx ^46–49^. Calcium is a well-known inducer of mitochondrial activity by increasing TCA cycle activity ^65–67^ (Figure 6G). To test this model, we examined the levels of cytosolic calcium (Fura-2) in control and OMP expressing egg chambers and found that OMP expression led to a subtle decline in cytosolic calcium(Figure 7A). A similar reduction in cytosolic calcium levels was observed in mammalian cells(Figure. 7B). In contrast, expressing OMP in either *Drosophila* or mammalian fibroblasts (Rhod-2) stimulates a roughly 2 fold increase in mitochondrial calcium (Figure. 7 C&D). In the face of starvation in flies and serum starvation in mammalian cells mitochondrial calcium levels drop significantly. However, OMP expression prevents this drop from occurring suggesting OMP functions to maintain or enhance mitochondrial calcium levels. To test if increasing calcium levels in flies induces mitochondrial activity like what we observe with OMP. We treated Drosophila egg chambers acutely (1hr) with a 10X calcium media (10 mg/L). We found treating cells with exogenous calcium induces a very similar induction of respiration to what we observe with OMP expression supporting a role of calcium as an inducer of mitochondrial function(Figure.7 E). These data suggest a model where OMP enhances calcium influx into the mitochondria to stimulates TCA cycle activity to improve membrane potential and boost respiration(Figure 7F).

**Figure 7.**
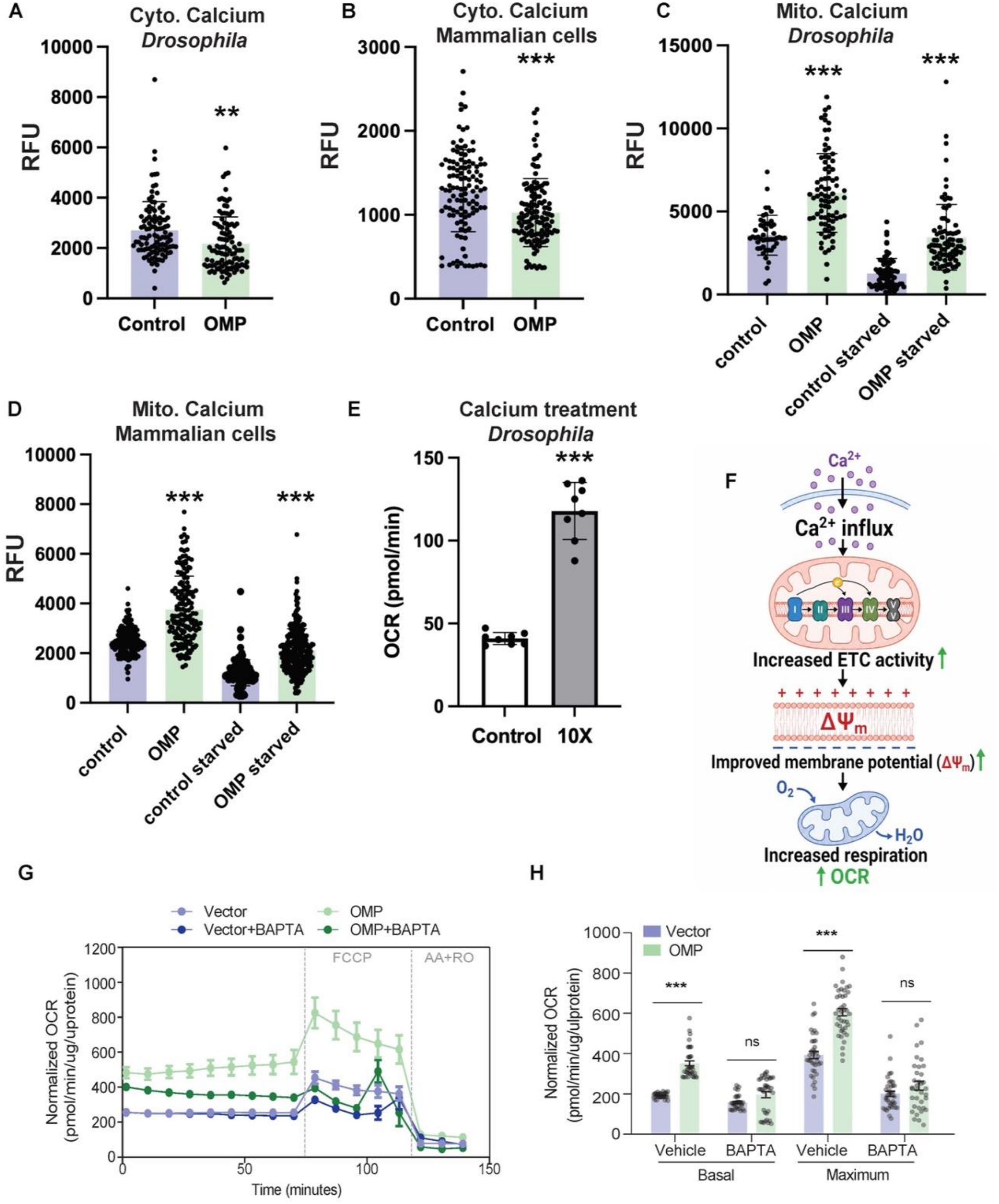
OMP improves mitochondrial health by enhancing mitochondrial calcium uptake. A) Fura-2 based cytosolic calcium measurements for *Drosophila* stage 8 egg chambers (∼30 females and 3-4 egg chambers / female) from control and OMP overexpression flies. B) Fura-2 based cytosolic measurements from control and OMP overexpressing Fibroblasts that are either fed or serum starved (N=117 cells). C) Rhod-2 based mitochondrial calcium measurements of stage 8 egg chambers from control, OMP(expressing), control starved, and OMP starved females(n=50+). D) Rhod-2 based mitochondrial calcium measurements from control, OMP(expressing), control serum-starved, and OMP serum-starved mouse fibroblasts (n=120+) (3 replicate experiments with 40 cells measured each). E) OCR measurement from *Drosophila* egg chambers acutely treated (1hr) with 10X calcium (10 mg/L). (n=8) 10-egg chambers per sample. F) Model for how Calcium uptake induces mitochondrial respiration G) OCR measurements of 11055 Met^low^ cells that express either vector or OMP. An additional BAPTA (20 μM) or vehicle injection at the first time point was added to the program to assess the role of intracellular calcium in OMP function. (n=10 independent replicates) H) Quantification of basal and maximal respiration capacity from 11055 Met^low^ cells that express either Vector or OMP with or without BAPTA treatment. (n=10 independent replicates) Data points represent individual egg chambers pooled from at least 20 females; statistical tests were performed using biological replicate means where appropriate. For mammalian cells the calcium imaging data is compiled from 3 independent experiments. Differences between two groups were analyzed by unpaired t test. For differences among multiple groups, one-way analysis of variance (ANOVA) followed by Tukey’s test was used. Differences between multiple groups with two variations were analyzed by two-way ANOVA. ns, not significant, **p<0.01, \*\*\**p* < 0.001.

To assess the contribution of mitochondrial calcium uptake to OMP-mediated increases in mitochondrial activity, we employed a pharmacological approach that allowed us to independently modulate calcium availability and mitochondrial calcium uptake while minimizing potential confounding effects. We began by testing calcium dependence using intracellular calcium chelation. BAPTA treatment completely blocked OMP-mediated respiratory rescue, demonstrating that calcium availability is required for OMP function(Figure 7 G&H). We also found that treating cells with a MCU inhibitor (Ru265) reduces the high level of respiration caused by OMP-overexpression suggesting OMP’s effects are likely MCU dependent (Figure Supplement7E). These data, together the observed increase in Rhod-2 mitochondrial calcium and the ability of exogenous calcium to phenocopy OMP-induced respiration, support a model in which OMP enhances mitochondrial function by promoting mitochondrial calcium uptake and calcium-dependent activation of mitochondrial metabolism (Figure 7F).

## Discussion

This study highlights the potential of host–symbiont metabolic relationships as powerful platforms for discovering novel biological tools and therapeutic candidates. Intracellular symbionts offer privileged access to proteins and small molecules that specifically modulate mitochondrial—and potentially other organelle—function. By utilizing our mass-spec-based approach, our pipeline provides the opportunity to identify both protein and small-molecule effectors. Unlike traditional drug discovery approaches that rely on large-scale screening and iterative chemical optimization, our strategy leverages millions of years of co-evolution to reveal naturally optimized effectors that enhance organelle function and hold promise for treating metabolic diseases.

Intracellular symbionts live inside host cells, so they must alter host metabolism in precise, non-harmful ways: they need nutrients and a protected niche but cannot exploit the host like parasites do. Successful symbionts therefore maintain a dynamic balance—taking what they require while providing benefits that improve host fitness or resilience, ensuring the partnership is favored by natural selection. Reprogramming can involve redirecting nutrient flow, adjusting signaling pathways that control growth and stress responses, and fine-tuning organelle function; because excessive or mistimed changes would damage cells or trigger immune reactions, these interventions must be subtle and context-sensitive.

Importantly, host sensing and regulatory systems can tune symbiont activity in response to metabolic state, nutrient availability, and physiological stress, allowing the relationship to remain adaptive rather than harmful. Here, we identify OMP as a novel microbial effector that activates quiescent mitochondria, improves mitochondrial physiology, and restores function in models of mitochondrial dysfunction. In addition to defining a new tool for mitochondrial research, this work reveals a molecular route by which microbes regulate host bioenergetics and provides a foundation for developing new approaches to mitochondrial and metabolic disease.

Our work demonstrates that *Wolbachia* profoundly reprograms host redox metabolism to sustain its intracellular persistence. We show that limiting host NAD⁺ levels effectively eliminate Wolbachia, revealing a dependence on host redox cofactors for bacterial maintenance. Conversely, supplementing metabolites that feed into cysteine biosynthesis—an essential pathway for maintaining cellular redox balance—reduces Wolbachia numbers, indicating that perturbations in host thiol metabolism can compromise the symbiont’s fitness. Together, these findings suggest that targeting host redox pathways provides a powerful, host-centered strategy for eradicating *Wolbachia*. Moreover, OMP as a tool to modulate mitochondrial activity and redox balance across species establishes a novel framework for manipulating redox metabolism for basic research and the development of therapeutic approaches.

Current treatments for mitochondrial disease primarily focus on restoring redox balance, which, while beneficial, fails to address core functions such as ATP production, biosynthesis, and mitochondrial signaling. Mitochondria are not passive biochemical compartments; they rely on key physiological drivers like membrane potential, calcium levels, pH, and redox state. Our work with the *Wolbachia*-derived protein OMP shows that restoring specific physiological features—particularly membrane potential and mitochondrial calcium levels—can broadly enhance mitochondrial function. Impaired mitochondrial calcium uptake is a well-established hallmark of both aging and mitochondrial disease. Although oxidative and redox stress are often emphasized as key contributors to mitochondrial dysfunction, the importance of restoring calcium flux to the organelle is frequently overlooked in therapeutic strategies. This is partly because overexpressing endogenous mitochondrial calcium channels can disrupt normal regulatory mechanisms, leading to harmful pathological effects. In contrast, OMP has evolved over millions of years to enhance mitochondrial function without compromising these intrinsic control systems. OMP expression improves mitochondrial respiration and redox balance while maintaining physiological calcium regulation, allowing mitochondria to remain responsive to nutrient signals and cellular stress. The result is a population of mitochondria that operate with greater efficiency and redox stability yet retain the flexibility required to support diverse physiological functions.

During oogenesis, mitochondria naturally reduce their activity to minimize reactive oxygen species (ROS) production and maintain elevated NAD⁺ levels ^39,40^. However, OMP expression further enhances this protective state by lowering ROS levels beyond normal physiological levels and increasing the NAD⁺/NADH ratio by two- to threefold. Elevated ROS production and a significant decline in the NAD⁺/NADH ratio are key drivers of the age-related decline in oocyte quality ^68–71^. Indeed, increased oxidative stress and impaired nicotinamide metabolism are major contributors to aging across many tissues and organisms ^72,73^.

OMP provides a unique mechanism to improve mitochondrial respiration, coupling efficiency, and redox balance while simultaneously suppressing mitochondrial ROS production. These findings suggest that OMP expression represents an effective strategy to counteract the physiological aspects of aging. This is exemplified by our data showing that OMP expression improves oocyte quality in aged females. These findings identify OMP as a candidate tool for restoring mitochondrial physiology in settings marked by reduced membrane potential, impaired calcium handling, and oxidative stress.

Our findings support a model in which OMP improves mitochondrial health by, either directly or indirectly, enhancing mitochondrial calcium levels. OMP lowers cytosolic calcium while increasing mitochondrial calcium in both *Drosophila* egg chambers and mammalian cells, and it preserves mitochondrial calcium during starvation or serum deprivation. This calcium flux is functionally important: acute calcium treatment increases respiration in egg chambers, whereas calcium chelation with BAPTA blocks OMP-dependent restoration of respiration in MetLow cells. Thus, OMP does not simply increase oxygen consumption; it promotes calcium-dependent mitochondrial activation, potentially through enhanced TCA cycle activity, leading to improvements in membrane potential, respiratory coupling, and redox balance. By restoring mitochondrial calcium handling while maintaining efficiency, OMP provides a distinct mechanism for improving mitochondrial function in aging and disease states marked by impaired calcium uptake, reduced membrane potential, and oxidative stress.

Together, these findings support a model in which OMP enhances mitochondrial function through a calcium-dependent mechanism. OMP, either directly or indirectly, increases mitochondrial calcium accumulation, preserves mitochondrial calcium during metabolic stress, and requires intracellular calcium availability to restore respiration. Because OMP is highly divergent from mammalian porins, defining whether it functions as a direct calcium-permeable channel, alters mitochondrial calcium access, or remodels calcium handling at mitochondria-associated contact sites will require future structure-function and biophysical studies.

Unlike typical interventions that stimulate mitochondrial activity through uncoupling—often at the cost of efficiency and increased oxidative stress—OMP expression uniquely improves respiration and redox balance. This dual benefit provides tools capable of enhancing mitochondrial function without inducing dysfunction, enabling a more accurate assessment of mitochondrial contributions to aging and disease. These findings identify OMP as a candidate tool for restoring mitochondrial physiology and establish a framework for developing symbiont-derived mitochondrial modulators. More broadly, this work presents a novel framework for tool discovery, leveraging naturally evolved symbiont–host metabolic interactions to reveal mechanisms and effectors that traditional methods may overlook. While our study focused on mitochondria, this strategy can be applied to other organelles and species interactions to accelerate tool development across a range of diseases.

## Acknowledgements

We thank the BDSC and ATCC for sharing stocks and reagents. We would like to thank Giannacola Genovese (MDACC) and Ralph Deberardinis for the Met^low^/Met^high^ cell lines and UQCRC2 mutant H460 cells (and controls). We would also like to thank the CRI Metabolomics core facility (CPRIT# RP240494) for their assistance with our metabolomics analysis. In addition, we thank Michael Buszczak and George DeMartino for their helpful comments and suggestions while preparing this manuscript. MHS is supported by generous funding from the NIH/NIA (R01AG067604), the Welch Foundation (I-2015-20190330), the W.W. Caruth Jr Foundation, and the UTSW (UT Southwestern) Endowed Scholars program.

## Data Availability

All data generated or analyzed during this study are included in the manuscript and supporting files. LC/MS data raw abundances are provided in supplemental tables. Raw LC/MS data is available at MassIVE under accession number MSV000098323

## MATERIALS AND METHODS

### 1. Cell culture

NIH-3T3 cells (ATCC #CRL-1658), 11055 Met-low, and 10952 Met-high (PMID: 39143213) ^64^ were cultured in DMEM supplemented with 10% fetal bovine serum (FBS) and 1% penicillin/streptomycin. H460 wild-type and H460 UQCRC2⁻/⁻ cells (PMID: 37214913) ^62^ were maintained in RPMI-1640 with 10% FBS and 1% penicillin/streptomycin. For UQCRC2⁻/⁻ cells, the medium was additionally supplemented with 1 mM sodium pyruvate and 100 µg/mL uridine. All cell lines were cultured at 37°C in a humidified incubator with 5% CO₂.

### 2. Fly maintenance

All flies were maintained on standard molasses-based food as described in our previous publications. Unless otherwise noted, flies were reared at 25°C and fed fresh yeast paste for at least 48 hours prior to dissection and sample collection. *Wolbachia*-cured W1118 and MTD-GAL4 flies were generated by treating with 50 µg/mL tetracycline, following established protocols, and the absence of *Wolbachia* was confirmed by PCR (PMID: 22808174) ^74^. For DAAO experiments, DAAO expression was driven by MTD-GAL4. To induce ROS production, flies were fed food supplemented with 1 mg/mL D-alanine, the substrate for the DAAO reaction, as previously described (PMID: 39535785) ^75^. For NAD precursor feeding experiments, parental flies were allowed to lay eggs on food containing the indicated compounds for 48 hours, after which they were removed. The resulting progeny were collected and used for individual experiments

### 3. Crude mitochondria extraction

The crude mitochondria extraction was obtained following the instruction of tissue mitochondria isolation kit (Thermo Scientific™, #89801). Briefly, pre-chilling the grinder and adding protease inhibitors to isolation reagents immediately before use. After washing and finely cutting 60-100 pairs of *Drosophila* ovaries, it is homogenized on ice in BSA/Reagent A solution. Mitochondria Isolation Reagent C is then added, and the mixture is gently inverted before sequential centrifugation steps: first at 700 × g to remove debris, then at 12,000 × g to pellet mitochondria. The mitochondrial pellet is washed with buffer, centrifuged at 12,000 × g, and kept on ice for downstream applications, with freeze-thaw cycles avoided to maintain mitochondrial integrity.

### 4. Sucrose gradient purification for mitochondria devoid of *Wolbachia*

To purify mitochondria from crude fractions using a sucrose density gradient, prepare 60%, 55%, 50%, 45%, 40%, 35%, and 30% (w/v) sucrose solutions in homogenization buffer (10 mM Tris-HCl, pH 7.4, 1 mM EDTA) and filter them. In a Beckman Ultra-Clear centrifuge tube, layer 1.5 mL of ice-cold 60% sucrose at the bottom, followed by 1.5 mL of each successive sucrose concentration, from 55% down to 30%. Carefully layer 1.5 mL of the crude mitochondrial fraction—pre-diluted in isolation buffer (10 mM Tris-HCl, pH 7.4, 250 mM sucrose, 1 mM EDTA)—on top of the 30% layer. Centrifuge the tube using a Beckman SW41 Ti rotor at 134,000 × g (33,000 rpm) for 1 hour at 4°C. After centrifugation, intact mitochondria free of *Wolbachia* will concentrate at the 50% sucrose layer. Gently remove the upper layers to expose the mitochondrial band, then extract it using a cut pipette tip and transfer to a clean 1.5 mL microcentrifuge tube. To minimize osmotic shock, gradually dilute the sample dropwise with homogenization buffer (4–5× dilution) to reduce sucrose concentration to ∼15%. Finally, centrifuge the sample at 16,000 × g for 30 minutes at 4°C to pellet the purified mitochondria. Discard the supernatant and proceed with downstream applications such as proteomic analysis.

### 5. *Wolbachia* level quantification

#### 5.1 genome DNA extraction

To extract genomic DNA from *Drosophila*, 15 freshly fed flies or 40 pairs of ovaries are flash-frozen at –80°C and homogenized in Buffer A (100mM pH 7.5 Tris-HCl, 100mM EDTA, 100mM NaCl and 0.5% SDS) using a tissue grinder. After thorough grinding, the mixture is incubated at 65°C for 30 minutes to lyse cells. A salt precipitation step using a 1:2.5 mixture of 5M KOAc and 6M LiCl is performed on ice to remove proteins and debris, followed by centrifugation. The clarified supernatant is transferred, and DNA is precipitated with isopropanol, then washed with cold ethanol and resuspended in TE buffer.

#### 5.2 Quantitative PCR detection

Total DNA was extracted from flies in the indicated experimental groups. Quantitative PCR (qPCR) was performed using 2× Universal SYBR Green Fast qPCR Mix (Abclonol, #RK21203) on a real-time PCR system. *Wolbachia* levels were quantified by measuring the expression of the *Wolbachia*-specific wMel gene and normalizing it to the *Drosophila* genomic reference gene act-5c. The primer sequences used were as follows:

wMel-F CAAATTGCTCTTGTCCTGTG;

wMel-R GGGTGTTAAGCAGAGTTACGG;

act5c–F GTGGGCGTGTCACGATTTC;

act5c–R GCTGCCTACGTCACTATTTTC

#### 6. Immunofluorescence staining for fly ovary

For each biological replicate, approximately 20–30 pairs of *Drosophila* ovaries were dissected in Grace’s medium containing 0.2% BSA. Ovaries were fixed in 4% formaldehyde for 20 minutes at room temperature, then rinsed and blocked in washing buffer (0.2% Triton X-100, 0.5% BSA) for 1 hour. Primary antibodies (ATP-5a, 1:1000, Abcam #ab14748; KDEL, 1:1000, Santa Cruz #sc-58774) were diluted in washing buffer and applied overnight at 4°C with gentle rocking. Samples were washed three times for 2–3 hours each, then incubated overnight at 4°C with secondary antibodies (Alexa Fluor 488 anti-rabbit and anti-mouse, both at 1:1000) in washing buffer. Following another set of three 2–3 hour washes, DAPI was added during the first wash for 20 minutes. Samples were mounted in Fluoroshield and imaged using a Zeiss Axiocam 503 with ZEN acquisition software. Image analysis was performed in Fiji, with only brightness and contrast adjusted; no other image parameters were altered. To quantify perinuclear enrichment of mitochondria or ER, nuclear regions of interest (ROIs) were expanded by a fixed number of pixels to define the perinuclear region. The original nuclear ROI was subtracted to create a ring-shaped perinuclear ROI. Enrichment was calculated by dividing the average intensity of this perinuclear ROI by the average intensity of the entire egg chamber.

#### 7. Developmental stages quantification of fly ovary

Approximately 20–30 pairs of fly ovaries from each biological replicate are dissected in Grace’s medium supplemented with 0.2% BSA. The ovaries are then transferred to cold phosphate-buffered saline (PBS), where they are gently dissociated and subsequently fixed in 4% formaldehyde for 20 minutes at room temperature. DAPI staining is performed in PBS for 20 minutes, followed by three washes with PBS. Samples are mounted in Fluoroshield for imaging. Quantification of the specified egg chamber stages is carried out based on egg chamber morphology and nuclear count.

#### 8. TMRE staining for fly ovary

For each replicate, 10–15 pairs of *Drosophila* ovaries were dissected in Grace’s medium and transferred to a 1.5 mL microcentrifuge tube. The medium was removed and replaced with 1× PBS containing 5 nM TMRE dye. Samples were incubated at room temperature for 10–15 minutes. Following staining, ovaries were washed three times with PBS for 2 minutes each. Samples were then mounted in 1× PBS for imaging. Images were captured using a Zeiss Axiocam 503 with ZEN acquisition software. Image processing and analysis were performed using Fiji, with only brightness and contrast adjusted.

#### 9. Plasmid construction

Plasmids for OMP and WSP expression in mammalian cells were constructed using the pcDNA™3.1(+) Mammalian Expression Vector (Thermo Fisher Scientific) and the Gibson Assembly® Cloning Kit. The coding sequences for OMP or WSP were PCR-amplified from *Wolbachia*-infected *Drosophila* genomic DNA and tagged at the C-terminus with a 3×FLAG epitope. The resulting OMP-3×FLAG and WSP-3×FLAG fragments were assembled into the pcDNA3.1(+) vector using Gibson Assembly. For the generation of *Drosophila* overexpression (OE) lines, OMP or WSP coding sequences were also PCR-amplified from *Wolbachia*-infected *Drosophila* genomic DNA and tagged at the C-terminus with a 1×FLAG sequence. These OMP-FLAG and WSP-FLAG fragments were first cloned into the pENTR™/D-TOPO® entry vector using the D-TOPO® Cloning Kit (Thermo Fisher Scientific, #K240020). Subsequently, the inserts were recombined into the pPW (UASp) destination vector via LR Clonase® II-mediated recombination. The resulting constructs were sequence-verified, purified, and sent for microinjection. Transgenic fly lines were generated and chromosomally mapped by BestGene Inc.

#### 10. JC-10 staining for cells

To stain our mammalian cells for mitochondrial membrane potential imaging, we first removed the culture media from our 96-well black-walled, clear-bottom plate and replaced it with 50 µL per well of our freshly prepared 1X JC-10 dye-loading solution. We then incubated the plate at 37°C in a 5% CO₂ incubator for 45 minutes, taking care to keep the samples completely protected from light. Following incubation, we skipped any washing steps to prevent cell detachment and dye leakage; instead, we added 50 µL per well of Assay Buffer B directly to the wells to mask background fluorescence. We immediately transferred the plate to our fluorescence microscope to capture the live cells, quantifying mitochondrial depolarization by measuring the ratiometric shift from orange-red J-aggregates in healthy mitochondria (Ex/Em = 540/590 nm) to green monomers in depolarized mitochondria (Ex/Em = 490/525 nm).

#### 11. NAD+/NADH quantification

The NAD⁺/NADH ratio was measured using the Sigma-Aldrich NAD⁺/NADH Quantification Kit (#MAK468), following the manufacturer’s instructions. Briefly, ∼40 pairs of *Drosophila* ovaries were dissected in Grace’s medium, washed, and gently dissociated in cold PBS. Cells were pelleted by centrifugation at 125 × g for 10 minutes at room temperature. Each sample was homogenized in a 1.5 mL Eppendorf tube using 100 µL of either NAD⁺ Extraction Buffer (for NAD⁺ analysis) or NADH Extraction Buffer (for NADH analysis). Homogenates were heated at 60°C for 5 minutes, then neutralized by adding 20 µL of Assay Buffer and 100 µL of the opposite extraction buffer. After brief vortexing, samples were centrifuged at 14,000 × g for 5 minutes at room temperature. A 40 µL aliquot of the resulting supernatant was transferred to a clear-bottom 96-well plate and incubated with the reaction mixture according to the kit protocol. Absorbance was measured at 450 nm using a microplate reader. NAD⁺ concentration was determined by subtracting NADH from total NAD, and the NAD⁺/NADH ratio was then calculated.

### 12. Seahorse

#### 12.1 Fly ovary seahorse

“Mitochondrial activity in *Drosophila* ovaries was assessed using an 8-well Seahorse cell culture plate, following a previously described protocol (PMID: 26824655) ^39,40^. Ovaries from the indicated groups were dissected and incubated in Grace’s medium at room temperature for 2 hours to allow egg chambers to acclimate. From each sample, five stage 8, 10, or 14 egg chambers were randomly selected and placed into a single well of the Seahorse plate. Basal oxygen consumption rate (OCR) was measured four times per well at 25°C. Each experimental group included three wells, and each sample was analyzed in triplicate.

#### 12.2 Cell seahorse

Cellular oxygen consumption rate (OCR) and extracellular acidification rate (ECAR) were measured using an XFe24 Extracellular Flux Analyzer (Agilent Technologies). Briefly, 100,000 cells were seeded per well and incubated for 16–20 hours. Cells were then washed three times with Seahorse XF assay medium (Agilent #102353), supplemented with 2 mM glutamine, 1 mM pyruvate, 10 mM glucose, and penicillin-streptomycin (pH 7.4). Following medium exchange, cells were incubated at 37°C for at least 45 minutes before starting the assay. For UQCRC2⁻/⁻ H460 cells, the assay used the following compounds: Oligomycin A (1 μM), FCCP (2 μM), and a combination of Rotenone (1 μM) and Antimycin A (1 μM), as described previously (PMID: 37214913) ^62^. For Met-low and Met-high cell lines, the conditions were: Oligomycin A (2 μM), FCCP (4 μM), and Rotenone (2 μM) plus Antimycin A (2 μM), according to established protocols (PMID: 39143213). ^64^ After the assay, cells were lysed in 80 μL of RIPA buffer, and protein concentration was measured using a BCA assay kit (Thermo Scientific™, #A55864). OCR and ECR values were normalized to total protein content.

### 13. Scratch assay

Cell migration was assessed using a scratch assay. Cells were seeded in 6-well plates at a density that allowed them to reach 90–100% confluency within 24 hours. Once a uniform monolayer formed, a straight scratch was made through the center of each well using a sterile 200 µL pipette tip. Detached cells were removed by gently washing the wells twice with warm PBS. The initial wound area (0 h) was imaged immediately after scratching, and additional images were taken at designated time points to monitor wound closure. Wound areas were quantified using ImageJ, and the percentage of wound closure was calculated by comparing the scratch area at each time point to the initial area. All experiments were conducted in triplicate and independently repeated at least three times.

### 14. Trans-well assay

“Cell migration was evaluated using a 6-well system equipped with 3.0 μm pore size inserts (Corning, Cat# 3414). Each insert was placed in a well containing 2 mL of complete medium (10% FBS) in the lower chamber. Cells were serum-starved for 4 hours, then resuspended in serum-free medium and seeded into the upper chamber at a density of 1 × 10⁵ cells per well in a total volume of 1 mL. After incubation at 37°C for 48 and 72 hours, non-migrated cells on the upper surface of the membrane were carefully removed using a cotton swab. Migrated cells on the underside were imaged using bright-field microscopy.

### 15. Cell proliferation assay

Cell proliferation was assessed by direct cell counting in 96-well plates. Cells were seeded at a density of 1,000 cells per well in triplicate and cultured under specified experimental conditions. At designated time points, cells from individual wells were trypsinized and collected. Viable cells were stained with trypan blue and counted. Proliferation was determined by comparing the number of viable cells across time points.

### 16. Transient transfection with plasmids in cells

For transient expression of OMP-3×FLAG, WSP-3×FLAG, or vector control in mammalian cells, cells were seeded into 6-well plates and grown to approximately 70–80% confluency. Transfection was performed using Lipofectamine™ 3000 Transfection Reagent (Thermo Fisher Scientific, #L3000015) following the manufacturer’s instructions. Briefly, plasmid DNA was mixed with P3000™ reagent in Opti-MEM® Reduced Serum Medium and combined with Lipofectamine™ 3000 to form DNA-lipid complexes. These complexes were added to the cells, which were then incubated under standard culture conditions. Cells were harvested 48 hours post-transfection, followed by antibiotic selection with G418 sulfate prior to conducting downstream experiments.

### 17. Transmission electron microscopy

For transmission electron microscopy (TEM) analysis of mitochondrial morphology, 10–15 pairs of *Wolbachia*-infected and *Wolbachia*-cured *Drosophila* ovaries were dissected in Grace’s medium. After dissection, ovaries were washed twice with PBS and transferred into TEM fixation buffer. Samples were submitted to the UTSW EM Core Facility for processing, following a previously published protocol (PMID: 26324436) ^76^. Briefly, ovaries were fixed in 2.5% glutaraldehyde and 2% paraformaldehyde in 0.1 M sodium cacodylate buffer (pH 7.4) for 1–2 hours at room temperature, followed by post-fixation in 1% osmium tetroxide for 1 hour. Samples were dehydrated through a graded ethanol series (30% to 100%), infiltrated overnight with a 1:1 mixture of propylene oxide and Epon resin, then embedded in pure Epon and polymerized at 60°C for 48 hours. Ultrathin sections (70–90 nm) were cut using an ultramicrotome, mounted on copper grids, stained with 2% uranyl acetate and 0.2% lead citrate, and imaged using a transmission electron microscope at 80 kV.

### 18. Metabolomics

LC/MS-based metabolomics was performed as previously described (PMID: 34545253) ^39^. Ovaries from control and *Wolbachia*-infected flies were dissected, and 200 stage 14 egg chambers were collected per sample. Ten biological replicates were collected per condition, each derived from independent parental flies. Samples were flash-frozen in liquid nitrogen and stored until processing. Metabolites were extracted using a 1:1 acetonitrile:methanol mixture, centrifuged to remove debris, and dried using a low-temperature speed vacuum concentrator. Samples were submitted to the Children’s Research Institute (CRI) metabolomics core for processing, and the resulting data were returned for analysis (see Supplemental Table 1).

### 19. Proteomics

Mitochondria were purified using the serial sucrose gradient protocol described above, and total protein concentrations were quantified. Samples were loaded onto SDS-PAGE gels and run until the dye front reached approximately 0.5 inches. Gel lanes were then excised and submitted to the proteomics core for trypsin digestion and LC/MS analysis. The full proteomics dataset is provided in Supplemental Table 2. Raw mass spectrometry data were analyzed using Proteome Discoverer v2.4 SP1 (Thermo), with peptide identification performed using the Sequest HT algorithm against the UniProt protein database. Search parameters included a precursor mass tolerance of 10 ppm, a fragment mass tolerance of 0.6 Da, and allowance for up to three missed cleavages. Carbamidomethylation of cysteine was set as a fixed modification, and oxidation of methionine as a variable modification. The false discovery rate (FDR) threshold was set at 1% for all identified peptides.

### 20. Mitosox measurements of ROS

Mitochondrial ROS was measured using MitoSOX-green and a plate-reader assay. 3T3 cells (5 × 10⁴/well) were seeded in clear-bottom, black 96-well plates 24 h prior to the assay. Cells were treated with 10 mM NAC (1 h, 37 °C) for negative control or 150 μM AA (30 min, 37 °C) for positive control, washed twice with PBS, and incubated with 5 μM MitoSOX-Green (Thermo Scientific™, #M36009) in PBS for 10 min. Fluorescence was measured using a plate reader (Ex 488 nm/Em 510 nm).

### 21. Progeny survival rate of young and aged mothers

Crosses with 10 females and 4 males were set-up and allowed to mate overnight. These matings were allowed to lay eggs on regular vials without yeast for 12 hours. Eggs were then counted. We then counted the number of progeny that survive to adulthood. Data is expressed relative to controls (exp/control) to allow us to combine multiple experiments. These data are compiled from 10 experiments.

### 22. Quantification and analysis

Statistical analyses were performed using GraphPad Prism 8.0 (GraphPad Software, Inc.). Comparisons between two groups were conducted using unpaired t-tests. For comparisons among multiple groups, one-way ANOVA followed by Tukey’s post hoc test was used. Two-way ANOVA was applied when assessing multiple groups with two independent variables. Statistical significance is indicated as follows: *p* < 0.05, *p* < 0.01, and *p* < 0.001. The number of biological replicates for each experiment is provided in the corresponding figure legends.

### 23. Rhod-2 AM staining

*Drosophila* ovaries were dissected and washed 3 times with graces media. Tissue was incubated for 30 min at 25°C in graces media with 5µM Rhod-2 AM final concentration. Samples were then rinsed 3 times with fresh graces media before being imaged. The excitation and emission for Rhod-2 is EX=552 and EM=581.

### 24. Fura-2 AM staining

*Drosophila* ovaries were dissected and washed 3 times with graces media. Tissue was incubated for 30 min at 25°C in graces media with 2µM Fura-2 AM final concentration. Samples were then rinsed 3 times with fresh graces media before being imaged. The excitation and emission for Fura-2 is EX=340 and EM=510.

### 25. IP using VDAC1/porin antibodies

We dissected 100 pairs of ovaries from Wolbachia infected flies. We placed them in a tube with 500ul of 1XKPBS(136mMKCL, 10mM NA_2_HPO_4,_ and 2mM KH_2_PO_4_) and homogenized with a plastic pestle. We increase the volume to 1ml with cold 1XKPSB and centrifuged the lysate 2000xg for 2 minutes to clear the lysate of debris. The supernatant was transferred to a new tube with magnetic beads conjugated to VDAC/Porin polyclonal antibody (Abcam #15895) for 30 minutes. Beads were Isolated and washed 3 times with 1xKPBS. Beads were eluted with lysis buffer and sent for LC/MS detection of OMP.

---

**Figure Supplement 1.**
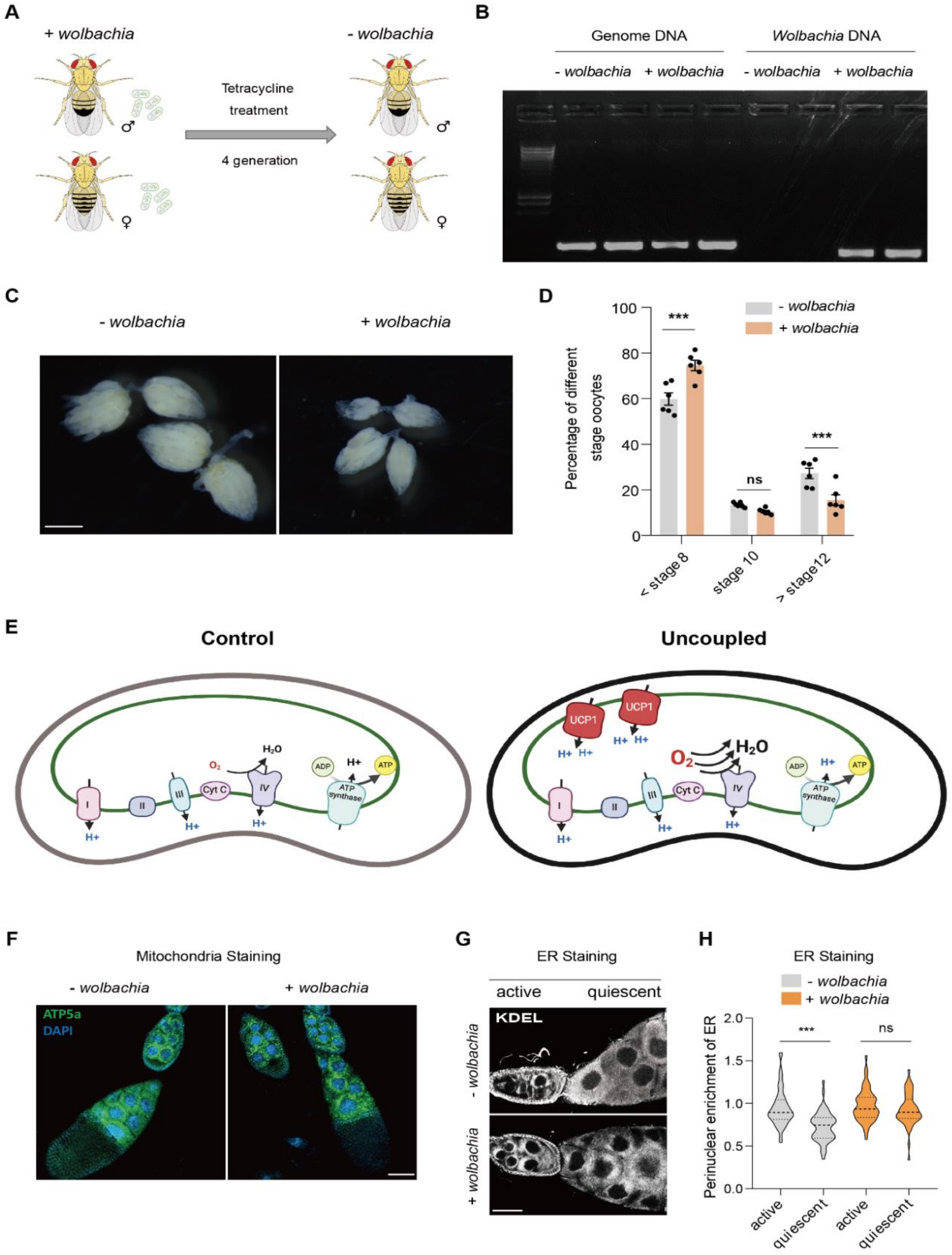
A) A model showing the strategy for preparing ctrl and *Wolbachia*-infected *Drosophila* lines. B) Representative agarose gel photos of PCR reactions detecting *Drosophila* genome DNA and *Wolbachia* DNA. C) Representative bright Images of *Drosophila* ovaries dissected from control and *Wolbachia*-infected flies. Scale bar, 200 μm. (n=6) D) Quantification of the indicated developmental stages in DAPI-stained ovarioles from control and *Wolbachia*-infected flies. (n=6) E) A model depicting how mitochondrial uncoupling induced respiration. F) Representative images if ovarioles stained with ATP5a (green) and DAPI (blue). G) Representative images of ovarioles stained with anti-KDEL antibodies from control and *Wolbachia*-infected ovarioles. Scale bar, 10 μm. (n=3) H) Quantification of the perinuclear enrichment of ER from control and *Wolbachia*-infected egg chamber at indicated stages by KDEL antibody staining. ER stands for Endoplasmic reticulum. Scale bar, 10 μm. (n=3) Data are presented as the mean ± SEM in (D), and the violin box plots in (H). ns, not significant, \*\*\**p* < 0.001.

**Figure Supplement 2.**
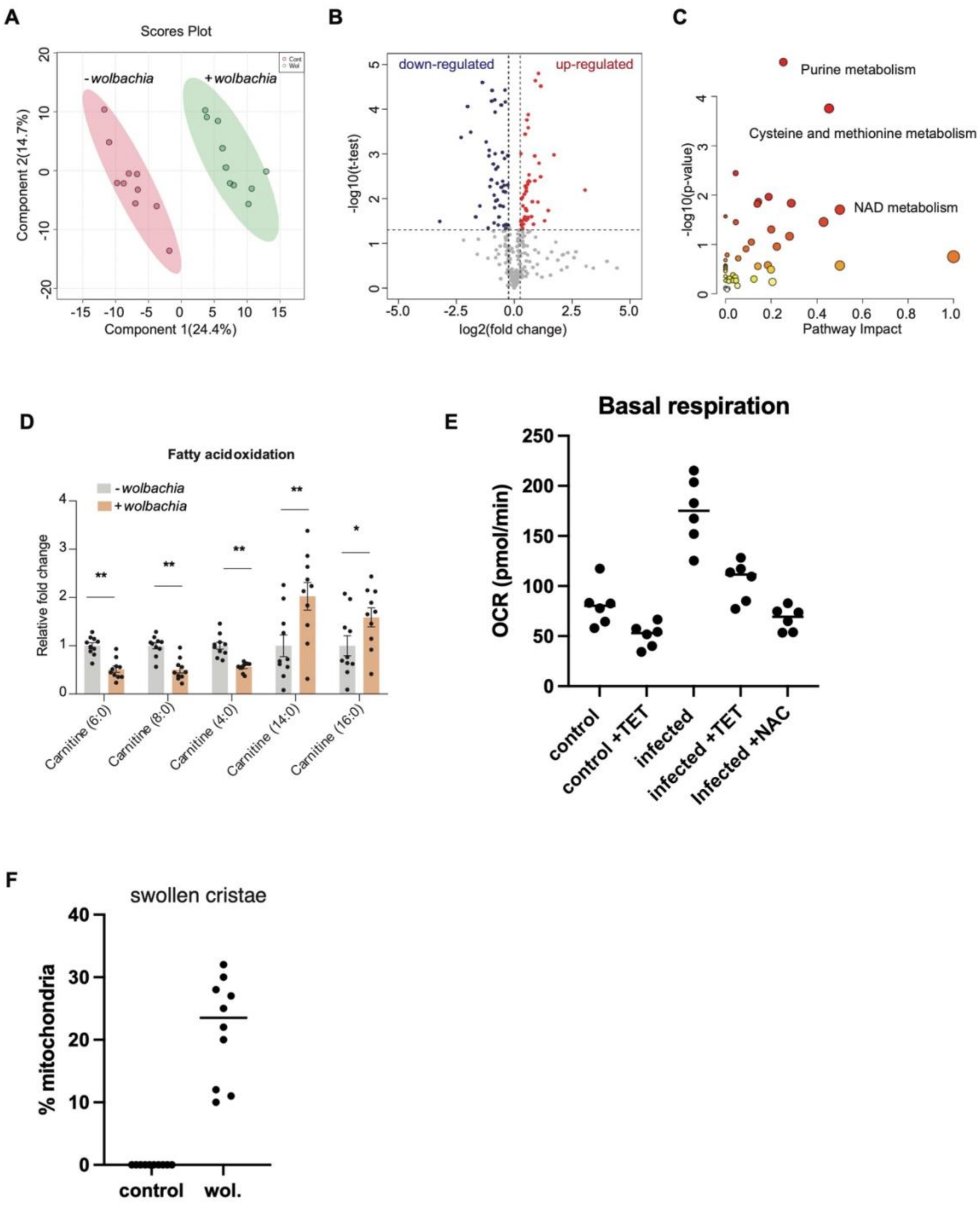
A) PLS plot for our LC/MS data examining control and *Wolbachia*-infected flies. Plotting significance of metabolite enrichment vs pathway impact. B) A volcano plot for our LC/MS data examining control and *Wolbachia*-infected flies. C) A graph plotting the significance of metabolite enrichment vs pathway impact. D) Measurements of indicated species Acyl-carnitine levels in control and *Wolbachia*-infected egg chambers. (n=10) E) OCR measurements from stage 14 oocytes acutely treated with 50 µg/ml (TET), and 10mM N-acetyl cysteine (NAC). F) Quantification of the percentage of mitochondrial that have swollen cristae. (n=10) Data are presented as the mean ± SEM in (D). \**p* < 0.05, \*\**p* < 0.01.

**Figure Supplement 3.**
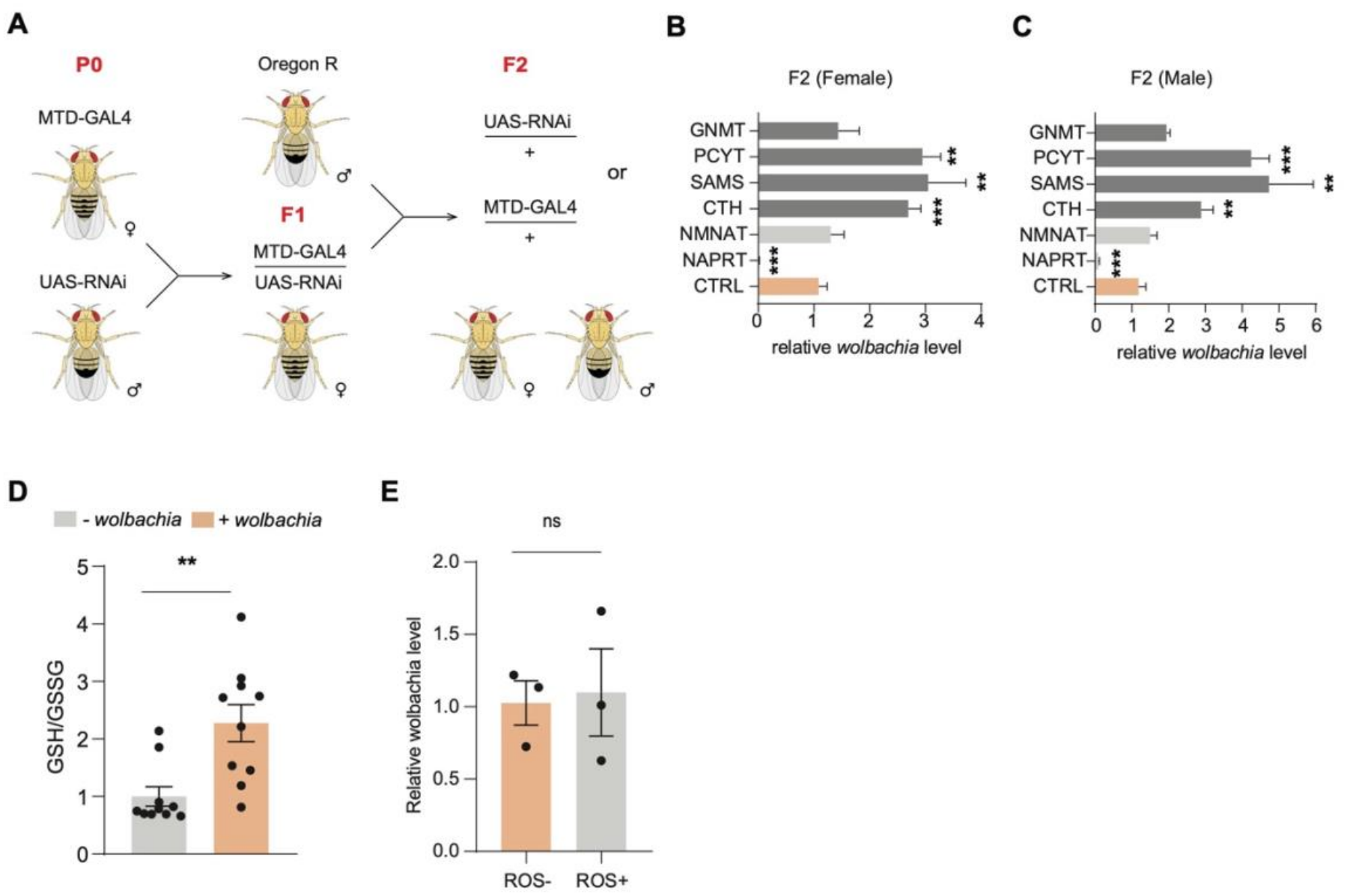
A) A model graph showing how we conduct germline specific RNAi and collect samples to detect the roles of indicated host genes in controlling *Wolbachia* DNA level. B) *Wolbachia* DNA levels of F2 generation female progeny of MTD-GAL4 drived indicated RNAi lines. (n=6) C) *Wolbachia* DNA levels of F2 generation male progeny of MTD-GAL4 drived indicated RNAi lines. (n=6) D) GSH/GSSG ratios for control and *Wolbachia*-infected ovaries. (n=5) E) *Wolbachia* DNA levels from control egg chambers and DAAO-expressing ovaries that produce high levels of ROS. (n=3) Data are presented as the mean ± SEM in (B-E). ns, not significant, \*\**p* < 0.01.

**Figure Supplement 4.**
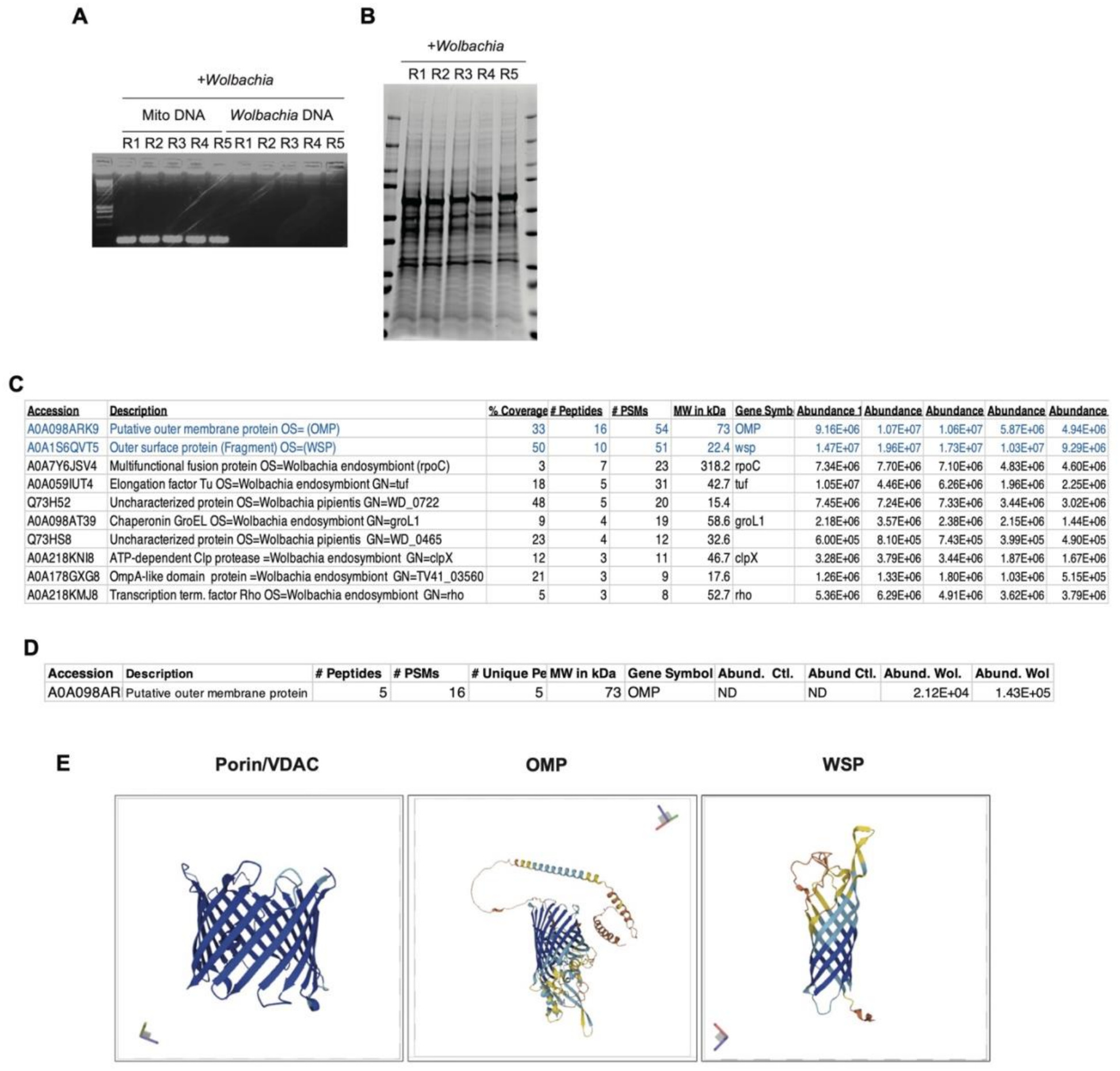
A) Agarose gel of PCR screening for mitochondrial DNA and *Wolbachia* DNA in our proteomics samples. B) A Coomassie-stained SDS gel of our mitochondrial proteomics experiments. C) A complete list of all Wolbachia proteins detected in our proteomics data. Proteins need at least 3 peptides to be considered present in mitochondrial fractions. D) Proteomic measurements of OMP presence in mitochondrial fractions isolated by immune precipitation. E) An AlphaFold structure prediction for the *Drosophila* Porin/VDAC(Accession# Q94920), *Wolbachia* OMP (Accession# A0A098ARK9), *Wolbachia* WSP. (Accession# A0A1S6QVT5). Data are presented as the mean ± SEM in (B). ns, not significant.

**Figure Supplement 5.**
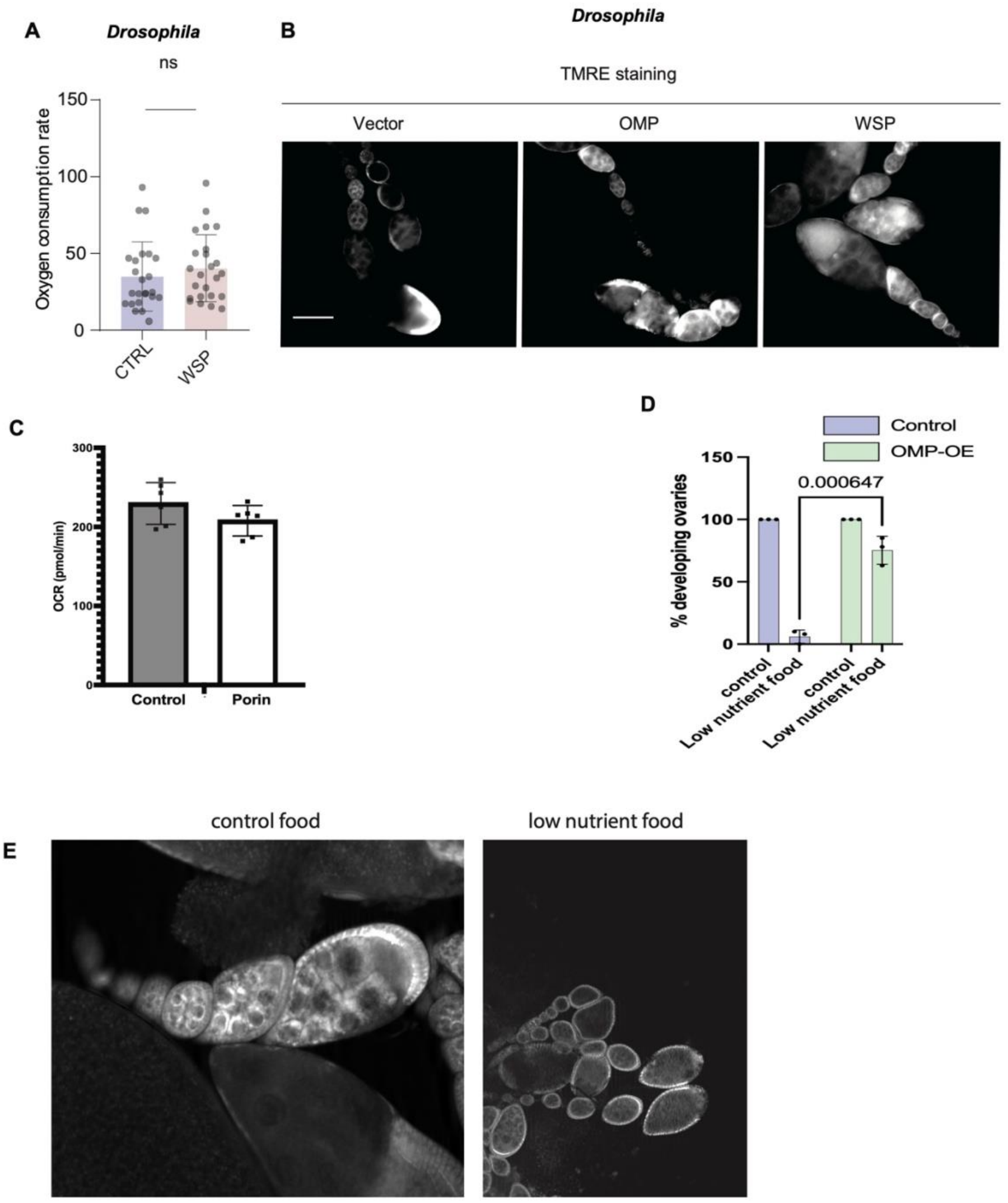
A) OCR measurements of *Drosophila* egg chambers overexpressing WSP in the germline. (n=12 independent replicates). B) Representative photos of mitochondrial membrane potential staining (TMRE) from *Drosophila* ovaries that overexpress either vector, OMP or WSP(MTD-GAL4). Scale bar, 20 μm. C) OCR measurements of *Drosophila* egg chambers overexpressing Porin/VDAC in the germline. D) Quantification of the effects of starvation on oogenesis in control and OMP-O/E (MTD-GAL4) flies. E) TMRE stained ovarioles from control and low nutrient fed flies.

**Figure Supplement 6.**
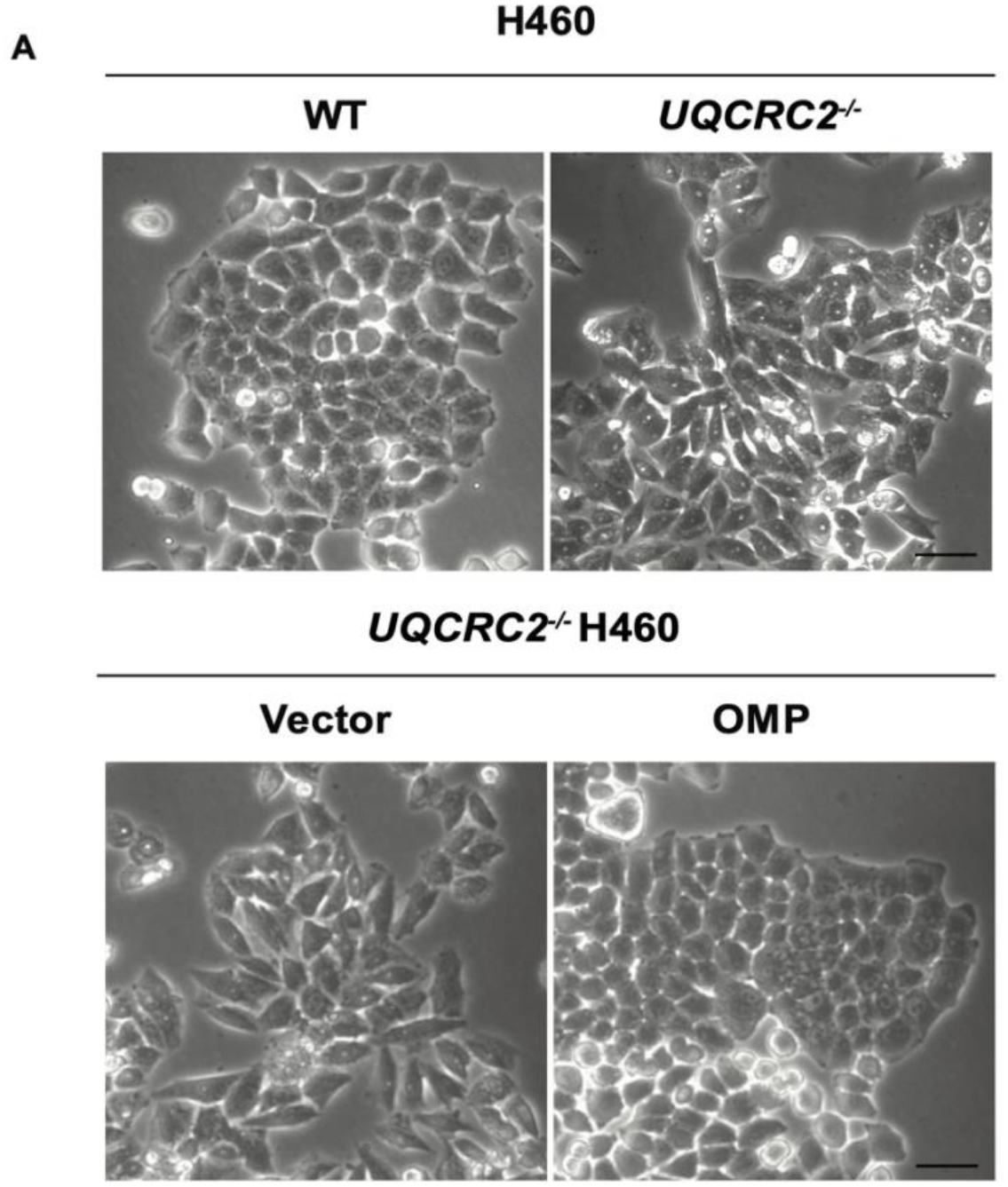
A) Bright field images of UQCRC2 WT or mutated H460 cells, and UQCRC2 mutated H460 cells expressing OMP or empty vector. Scale bar, 50 μm. (n=3)

**Figure Supplement 7.**
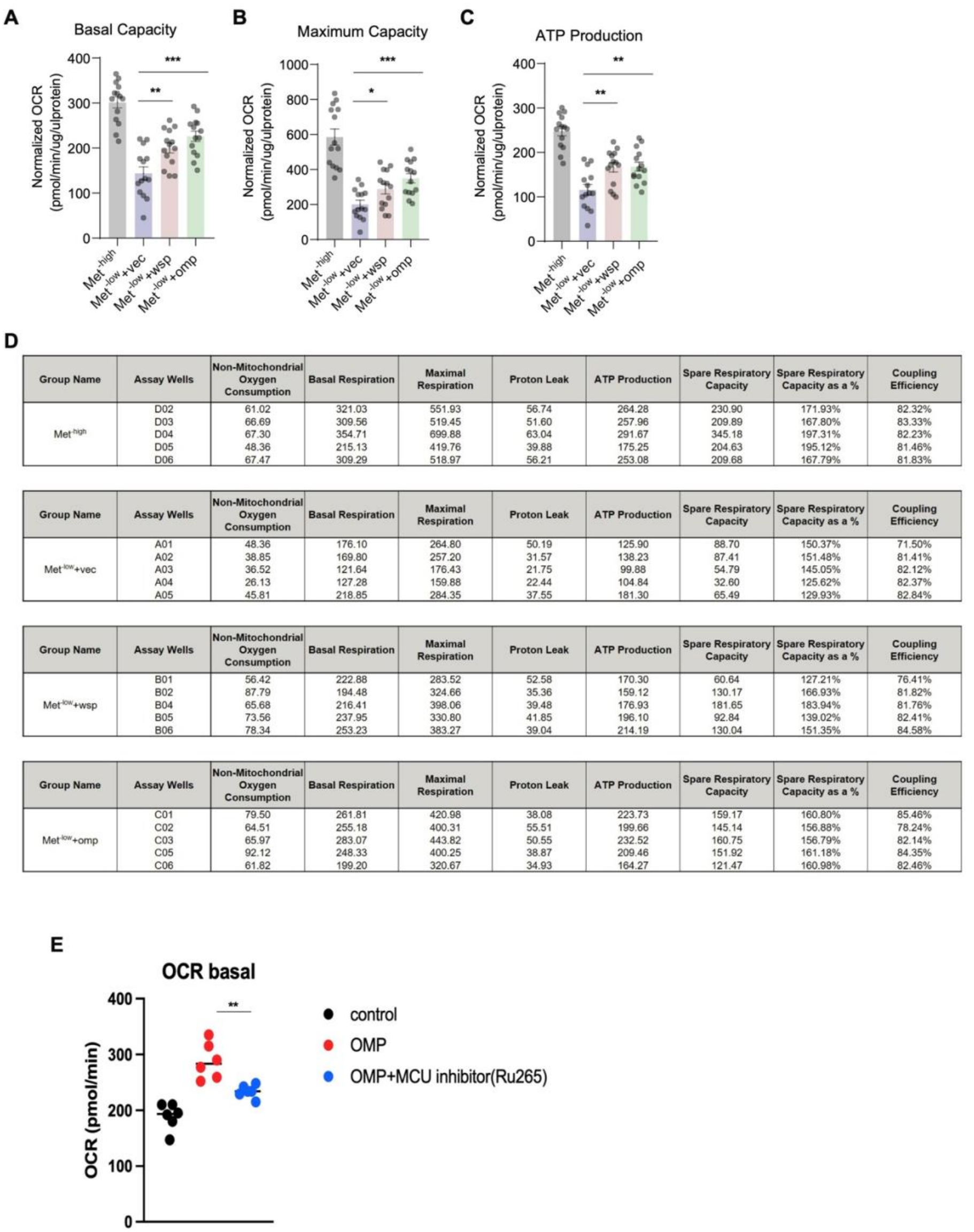
A) Quantification analysis of basal respiration activity in 11055 Met^low^ cells expressing either Vector, OMP or WSP. (n=15) (3 experiments combined) B) Quantification analysis of maximum respiration activity of 11055 Met^low^ cells expressing either Vector, OMP or WSP. (n=15) (3 experiments combined) C) Quantification analysis of mitochondrial ATP production for 11055 Met^low^ cells expressing either Vector, OMP or WSP. (n=15) (3 experiments combined) D) Raw seahorse data measurements of a representative experiment for the data presented in 11055 Met^low^ cells. E) Seahorse OCR measurements from control, OMP-overexpression, and OMP-overexpression + MCU inhibitor (20 µM Ru265). Data are presented as the mean ± SEM in (A-C). \*\**p* < 0.01, \*\*\**p* < 0.001.

